# A *Ttn* p.C29187R knock-in mouse model recapitulates skeletal muscle and respiratory features of Hereditary Myopathy with Early Respiratory Failure

**DOI:** 10.64898/2026.12.06.771745

**Authors:** Jiafeng Dai, Junduo Zhao, Xu’an Huang, Haisong Lu, Heng Sun, Yizhen Huang, Haoyu Cai, Hongyi Zhou, Yutian Niu, Mengyan Li, Jun Gao, Lulu Liu, Jiao Lu, Weiyun Chen, Yong Zhang, Jianxiong Shen

## Abstract

Hereditary myopathy with early respiratory failure (HMERF) is a titin-associated myopathy characterised by progressive skeletal muscle weakness and early respiratory involvement, but disease mechanisms remain incompletely understood owing to the limited availability of relevant animal models. Here, we generated a *Ttn* p.C29187R knock-in mouse model corresponding to the most frequently reported human HMERF *TTN* p.Cys31712Arg variant. To our knowledge, this is the first detailed phenotypic and molecular characterisation of this variant in a mouse knock-in model. Homozygous mutant mice developed a male-biased phenotype with skeletal muscle weakness, impaired motor performance and respiratory abnormalities, while heterozygous males showed milder functional and respiratory changes. Ultrastructural analysis revealed focal sarcomere abnormalities and sarcoplasmic reticulum swelling, whereas no overt cardiac abnormalities were detected in young adult mice. Skeletal-muscle transcriptomics revealed sarcomere-remodelling, stress-response and calcium-handling changes, while titin proximity proteomics highlighted proteostasis- and ER/SR-homeostasis-associated candidate proteins. Together, these findings establish *Ttn* p.C29187R knock-in mice as a disease-relevant model of HMERF and provide an in vivo framework for investigating the pathogenic consequences of HMERF-associated titin mutations.

**Graphic summary:** 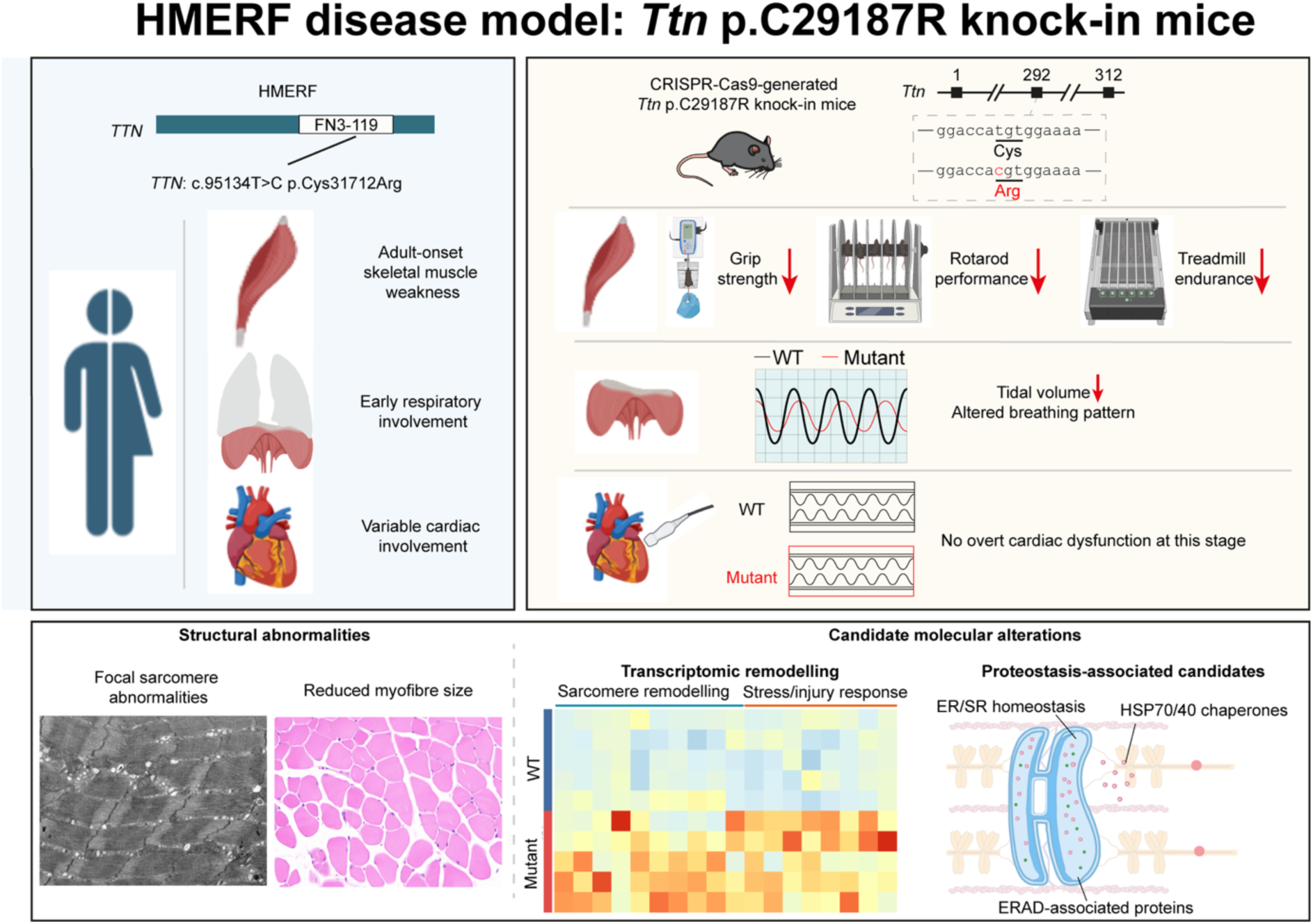

**Highlights:**

1. A Ttn p.C29187R knock-in mouse model recapitulates key skeletal-muscle and respiratory features of human HMERF.
2. Male homozygous mice develop skeletal muscle weakness and respiratory dysfunction.
3. Mutant muscle exhibits focal sarcomere abnormalities and disease-associated transcriptomic remodelling.
4. Titin proximity proteomics highlights proteostasis- and ER/SR-homeostasis-associated candidate proteins.

## Introduction

Titin, encoded by *TTN*, is a core determinant of sarcomere architecture(*1*), mechanical stability, mechanosignalling(*2*) and muscle homeostasis(*3, 4*). Pathogenic variants in *TTN* are associated with a broad spectrum of inherited disorders, collectively referred to as titinopathies, which may be inherited in either dominant or recessive patterns(*5–7*). Among these, hereditary myopathy with early respiratory failure (HMERF, OMIM#603689) is a distinct skeletal muscle titinopathy caused by missense variants clustered in the A-band FN3-119 (A150) domain(*8*).

Since the first report of HMERF(*9*), at least 19 disease-causing variants have been identified in this domain(*10*).

HMERF is clinically characterised by adult-onset proximodistal skeletal muscle weakness, early respiratory involvement, and reduced functional capacity(*8*). Typical histopathological features include subsarcolemmal cytoplasmic bodies (CB), myofibrillar disintegration and rimmed vacuoles (RV)(*11*). Although the clinical, pathological and genetic features of HMERF are now well characterised, the molecular mechanisms by which A-band *TTN* missense variants disrupt muscle homeostasis and drive progressive muscle dysfunction remain poorly understood. Progress in understanding HMERF pathogenesis has been hindered by two major challenges. First, the exceptional size of titin and its extensive isoform complexity have made full-length interrogation of the intact protein technically challenging in vitro(*12, 13*). Second, although recent preprints have begun to establish in vivo HMERF models in medaka(*14*) and mouse(*15*), adult mammalian models of the recurrent p.Cys31712Arg variant with integrated physiological, cellular and molecular assessment remain limited.

In the present study, we generated a *Ttn* p.C29187R knock-in mouse corresponding to the human *TTN* p.Cys31712Arg variant, the most frequently reported HMERF mutation and an autosomal-dominant allele in humans(*16–18*), to establish a disease-relevant in vivo model of HMERF. We systematically characterised skeletal muscle, respiratory and cardiac phenotypes by integrating functional testing, histological and ultrastructural analyses, titin proximity proteomics and transcriptomic profiling. Using this model, we sought to define the pathogenic consequences of this HMERF-associated titin mutation in vivo and to investigate how mutant titin affects sarcomeric integrity, muscle homeostasis and stress-related remodelling in young adult mice.

## Results

### Generation of the *Ttn* p.C29187R knock-in mouse reveals male-biased postnatal growth impairment

To investigate the in vivo consequences of the *Ttn* p.C29187R variant, we generated a mouse knock-in model with a mutation in *Ttn* (ENSMUST00000111846.9: c.87559T>C, p.C29187R) corresponding to the human mutation (NM_001267550.2: c.95134T>C, p.Cys31712Arg), by CRISPR-Cas9 zygote injection (Fig. 1A). After heterozygous intercrossing, we obtained *Ttn*^p.C29187R/C29187R^, *Ttn*^p.C29187R/+^ and *Ttn*^+/+^ (wild-type) mice, which were confirmed by Sanger sequencing (Fig. 1B). Analysis of 204 newborn mice from 16 independent heterozygous crosses yielded 47 wild-type, 105 heterozygous, and 52 homozygous mice, closely approximating the expected Mendelian ratio of 1:2:1 (Supplementary Fig. 1A). The sex distribution of the offspring was also balanced, with 97 females and 107 males, consistent with the expected 1:1 ratio (Supplementary Fig. 1B). Both *Ttn*^p.C29187R/C29187R^ and *Ttn*^p.C29187R/+^ mice were indistinguishable from their *Ttn*^+/+^ siblings at birth, indicating that the C29187R mutation is not lethal during embryonic and perinatal stages. Longitudinal monitoring of body weight from 4 to 24 weeks of age showed that male *Ttn*^p.C29187R/C29187R^ mice exhibited reduced body weight compared with *Ttn*^+/+^ littermates (Fig. 1C), with the difference becoming apparent from approximately 7 weeks of age, whereas heterozygous mice showed a milder phenotype. In contrast, female mice did not show a comparable phenotype (Supplementary Fig. 1C). Consistent with this, representative gross images at 24 weeks of age showed that *Ttn*^p.C29187R/C29187R^ males were visibly smaller than *Ttn*^+/+^ controls (Fig. 1D), whereas no obvious difference was observed in female mice (Supplementary Fig. 1D). Together, these data confirm successful establishment of the *Ttn* p.C29187R knock-in mouse model and demonstrate a male-biased postnatal growth phenotype in homozygous mutant mice.

**Fig. 1:**
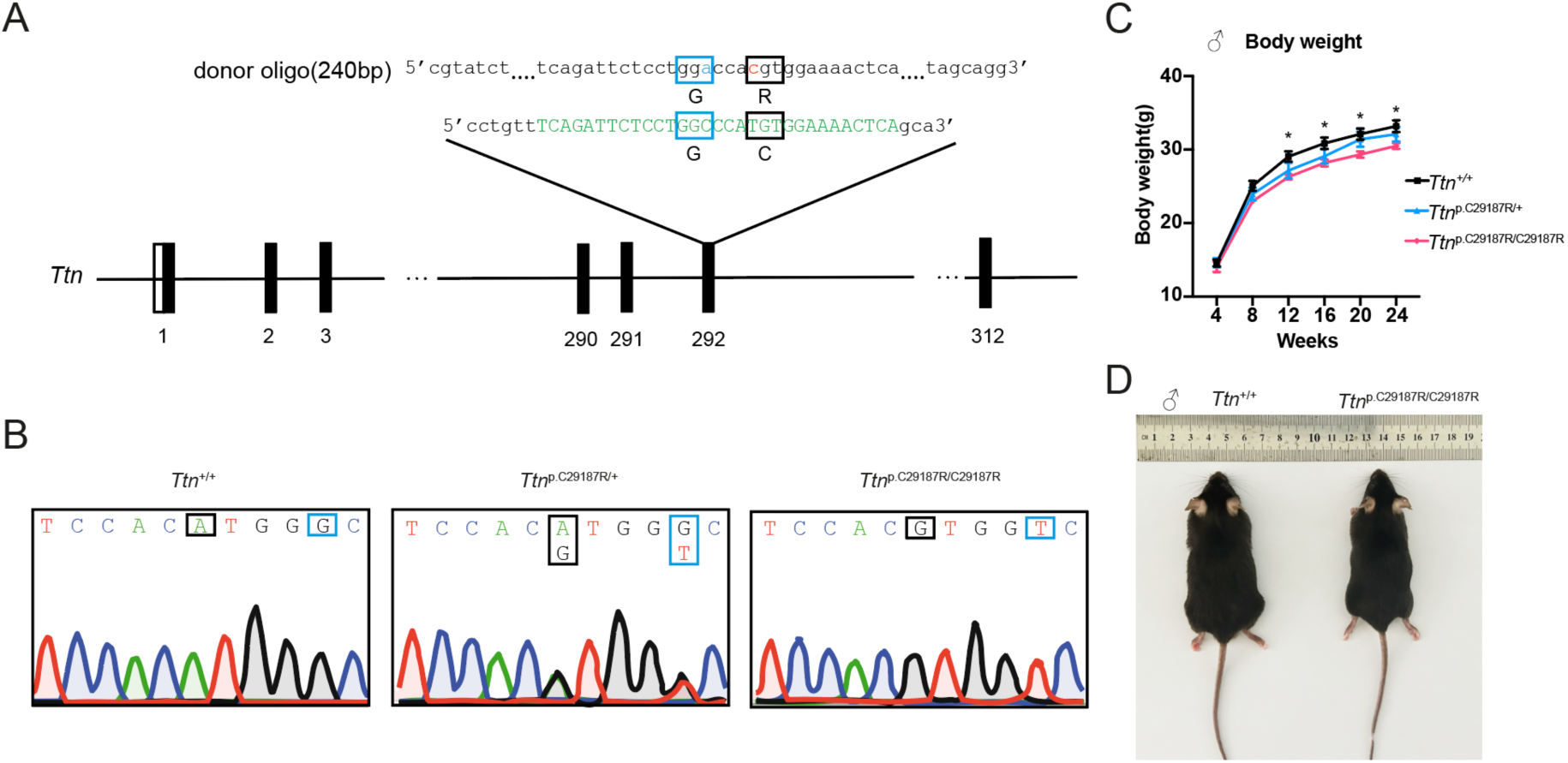
Generation and initial characterisation of the *Ttn* p.C29187R knock-in mouse model. **(A)** Schematic of the *Ttn* locus and the donor construct used to introduce the indicated nucleotide substitution(s) into exon 292. Variant numbering is based on Ensembl transcript ENSMUST00000111846.9. The black box indicates the target mouse c.87559T>C (p.C29187R) substitution, corresponding to the orthologous human *TTN* NM_001267550.2: c.95134T>C (p.Cys31712Arg) variant, whereas the blue box indicates a synonymous silent substitution introduced into the donor sequence to prevent Cas9 re-cutting. **(B)** Representative Sanger sequencing chromatograms confirming the wild-type, heterozygous, and homozygous genotypes. Sequencing traces are shown in reverse-complement orientation. The black frame marks the A>G change corresponding to the genomic T>C (p.C29187R) substitution, while the blue frame indicates the synonymous substitution. **(C)** Body weight of male mice of the indicated genotypes from 4 to 24 weeks of age. *Ttn*^+/+^ (black square, *n* = 12), *Ttn*^p.C29187R/+^ (blue triangle, *n* = 11) and *Ttn*^p.C29187R/C29187R^ (pink diamond, *n* = 12). Male *Ttn*^p.C29187R/C29187R^ mice showed reduced body weight compared with *Ttn*^+/+^ littermates, with the difference becoming apparent from approximately 7 weeks of age. Data are shown as mean ± SEM. ∗*P* < 0.05; ∗∗*P* < 0.01; mixed-effects model (REML) with Geisser-Greenhouse correction, followed by Tukey’s multiple-comparisons test. **(D)** Representative gross images of *Ttn*^+/+^ (left) and *Ttn*^p.C29187R/C29187R^ (right) males at 24 weeks of age.

### The *Ttn* p.C29187R mutation causes male-biased skeletal muscle dysfunction with focal sarcomere ultrastructural abnormalities

To determine whether the *Ttn* p.C29187R mutation affects skeletal muscle function, 12-week-old *Ttn*^+/+^, *Ttn*^p.C29187R/+^ and *Ttn*^p.C29187R/C29187R^ mice were subjected to grip strength, rotarod, and treadmill testing (Fig. 2A). *Ttn*^p.C29187R/C29187R^ male mice exhibited reduced grip strength and impaired motor performance, as evidenced by a shorter latency to fall on the rotarod and reduced treadmill running distance and duration, whereas *Ttn*^p.C29187R/+^ mice showed milder or intermediate deficits (Fig. 2B). In contrast, females did not show consistent impairment across functional assays, although a modest alteration in rotarod performance was observed (Supplementary Fig. 2A), suggesting that the phenotypes are more pronounced in males.

**Fig. 2:**
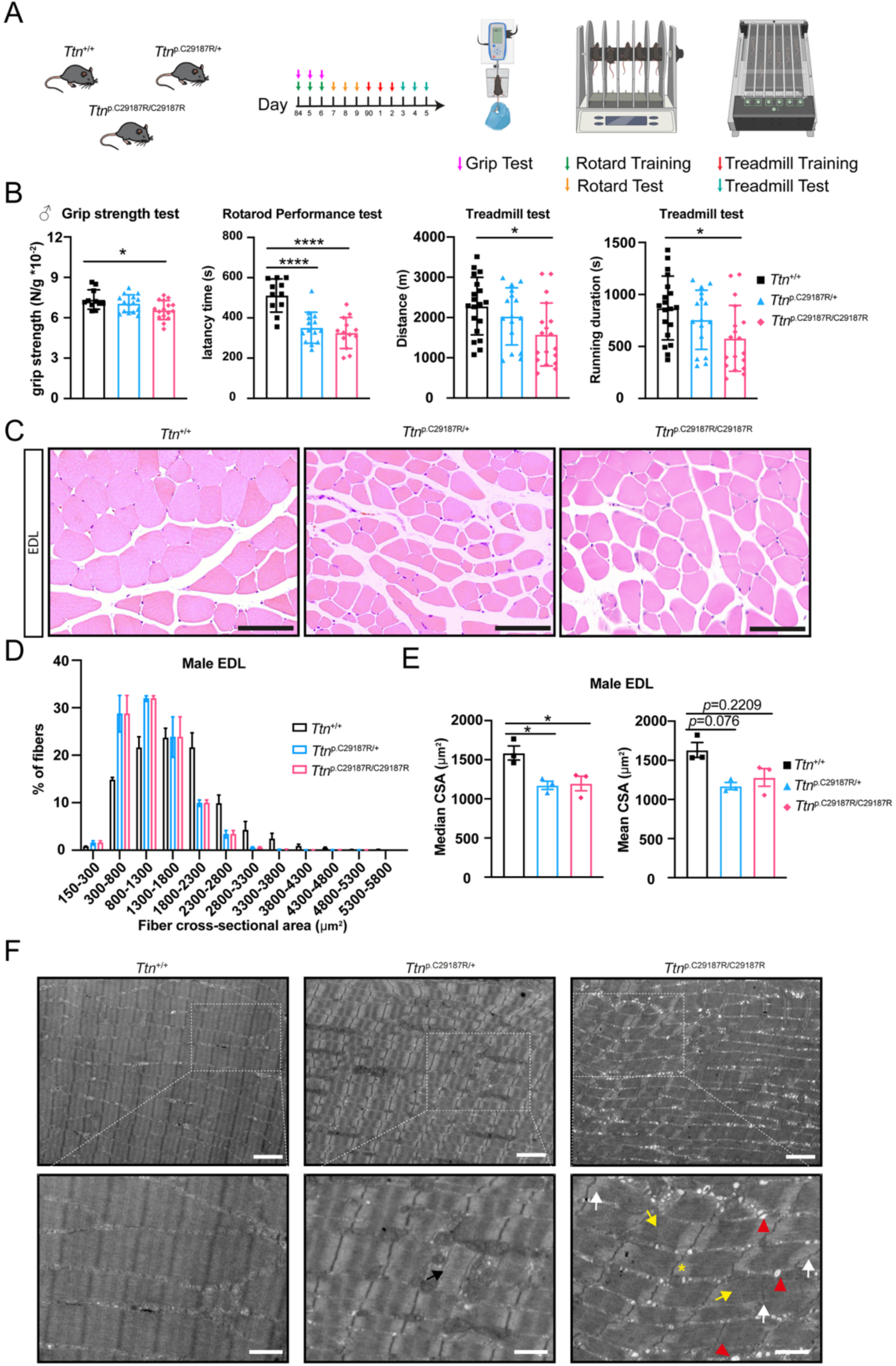
The T*t*n p.C29187R mutation impairs muscle performance and is associated with sarcomeric ultrastructural abnormalities. **(A)** Schematic of the behavioural testing paradigm in male *Ttn*^+/+^, *Ttn*^p.C29187R/+^ and *Ttn*^p.C29187R/C29187R^ mice. Mice were subjected to grip strength, rotarod, and treadmill testing according to the indicated schedule. **(B)** Quantification of grip strength, rotarod performance (latency to fall), treadmill running distance, and treadmill running duration in mice of the indicated genotypes. For grip strength, *n* = 11, 14 and 16 mice for *Ttn*^+/+^, *Ttn*^p.C29187R/+^ and *Ttn*^p.C29187R/C29187R^, respectively. For rotarod performance, *n* = 11, 14 and 13 mice, respectively. For treadmill testing, *n* = 19, 15 and 18 mice, respectively. Genotype symbols are as defined in Fig. 1. **(C)** Representative H&E staining of EDL muscle sections from 15-week-old male mice of the indicated genotypes. *n* = 3 mice per genotype. Scale bars, 80 μm. **(D, E)** Frequency distribution of myofibre CSA and quantification of per-mouse median and mean CSA in EDL muscles from 15-week-old male mice of the indicated genotypes. *n* = 3 mice per genotype. **(F)** Representative TEM overview images of TA from mice of the indicated genotypes, with enlarged views of the boxed regions shown below. Mutant muscle displayed focal sarcomere ultrastructural abnormalities, including focal myofibrillar disorganisation (black arrow) in *Ttn*^p.C29187R/+^ mice and more prominent sarcomere irregularities in *Ttn*^p.C29187R/C29187R^ mice. White arrows indicate distorted Z-lines; yellow arrows indicate distorted H-zones; yellow asterisks indicate I-band asymmetry; red arrowheads indicate dilated sarcoplasmic reticulum. *n* = 3 mice per genotype. Scale bars, 2 μm (upper panels) and 1 μm (lower panels). Data are shown as mean ± SEM (B, D, E). ∗*P* < 0.05; ∗∗∗∗*P* < 0.0001; Differences were analysed by one-way ANOVA, followed by Tukey’s multiple-comparisons test.

To determine whether these functional deficits were associated with overt muscle loss, we assessed the bulk weights of several skeletal muscles, including tibialis anterior (TA), extensor digitorum longus (EDL), soleus (SOL), gastrocnemius (GAS), quadriceps (QU), and diaphragm muscles. Muscle weights were largely unchanged in both male and female mice at this stage (Supplementary Fig. 2B, C), suggesting that impaired muscle performance was not simply attributable to overt muscle loss. We next examined H&E-stained skeletal muscle sections to assess whether the *Ttn* p.C29187R mutation was associated with myofibre pathology. In male EDL muscle, representative H&E sections suggested a shift toward smaller myofibres. Quantitative analysis revealed a leftward shift in myofibre size distribution, accompanied by a significant reduction in per-mouse median CSA and a similar but non-significant reduction in per-mouse mean CSA in mutant mice (Fig. 2C-E). TA muscle showed a milder trend toward smaller myofibre size, with less pronounced changes in CSA distribution and summary CSA measurements than those observed in EDL (Supplementary Fig. 2D-F). In females, representative H&E images of EDL and TA muscles showed no obvious histological abnormalities, and CSA distribution analyses did not reveal robust genotype-dependent changes (Supplementary Fig. 2G-I). However, no overt cytoplasmic body-like inclusions, which are considered a characteristic pathological feature of human HMERF(*11*), were identified in routine H&E sections from the muscles examined at this stage (Fig. 2C and Supplementary Fig. 2D, G). This relative lack of consistent histological abnormalities in females is in keeping with their milder functional phenotype and further supports a male-predominant skeletal muscle phenotype in this model.

Given the central role of titin in sarcomere architecture(*13, 19*), we next examined male TA muscle by transmission electron microscopy (TEM). Representative TEM images revealed focal ultrastructural abnormalities in mutant muscle, including distorted Z-lines and H-zones, local myofibrillar misalignment, occasional asymmetry of the flanking I-band regions and focal SR swelling (Fig. 2F). These abnormalities were heterogeneous across fields and were not uniformly present in all sarcomeres. Together, the TEM findings support focal sarcomere and SR ultrastructural involvement in mutant TA muscle.

Having established that the *Ttn* p.C29187R mutation causes skeletal muscle dysfunction and sarcomeric abnormalities, we next asked whether these changes were accompanied by alterations in myofibre metabolic properties. We therefore performed NADH-TR staining in TA and EDL, which are predominantly fast muscles, and in SOL, which is relatively slow, to assess oxidative staining patterns across muscles with distinct fibre-type composition(*20*). NADH-TR staining showed the expected muscle-specific metabolic pattern, with SOL exhibiting a higher proportion of oxidative fibres than the predominantly fast hindlimb muscles EDL and TA (Supplementary Fig. 3A). Across SOL, EDL and TA, no obvious genotype-dependent shift in oxidative versus glycolytic fibre distribution was observed (Supplementary Fig. 3B), suggesting that the functional impairment was not accompanied by major fibre-type-related metabolic remodelling at the stage examined.

Together, these findings indicate that *Ttn* p.C29187R mutant male mice develop skeletal muscle dysfunction accompanied by myofibre-size alteration and sarcomere ultrastructural abnormalities, despite largely preserved bulk muscle mass and the absence of overt cytoplasmic body-like inclusions. These structural abnormalities provide a plausible basis for the impaired muscle performance observed in mutant mice. Thus, at the stage examined, functional impairment and focal sarcomeric abnormalities were evident despite the absence of overt aggregate-rich pathology on routine histological assessment.

### The *Ttn* p.C29187R mutation causes male-biased respiratory dysfunction

Because early respiratory failure is a defining clinical feature of HMERF and gives the disease its name, we next asked whether the *Ttn* p.C29187R mutation affects respiratory function. We performed whole-body plethysmography in mice of the indicated genotypes at approximately 12 weeks of age (Fig. 3A). Notably, male *Ttn*^p.C29187R/C29187R^ mice showed a marked reduction in body weight-normalised tidal volume and minute volume, suggesting reduced ventilation relative to body mass (Fig. 3B). *Ttn*^p.C29187R/+^ mice also showed significant reductions in these respiratory parameters, including tidal volume and minute volume, although the overall phenotype was generally milder than that observed in homozygous mutants (Fig. 3B). In addition, *Ttn*^p.C29187R/C29187R^ males exhibited abnormalities in respiratory pattern and dynamics, including prolonged inspiratory and expiratory times, reduced breathing frequency and decreased body weight-normalised peak inspiratory flow, whereas *Ttn*^p.C29187R/+^ mice showed significant changes in expiratory time and peak inspiratory flow (Fig. 3C). In contrast, female mice did not show a robust genotype-dependent respiratory phenotype, although modest alterations were observed in selected plethysmographic parameters in some comparisons (Supplementary Fig. 4A). These findings indicate that the *Ttn* p.C29187R mutation is associated with male-biased respiratory dysfunction, with reduced body weight-normalised tidal volume representing a prominent feature of the phenotype.

**Fig. 3:**
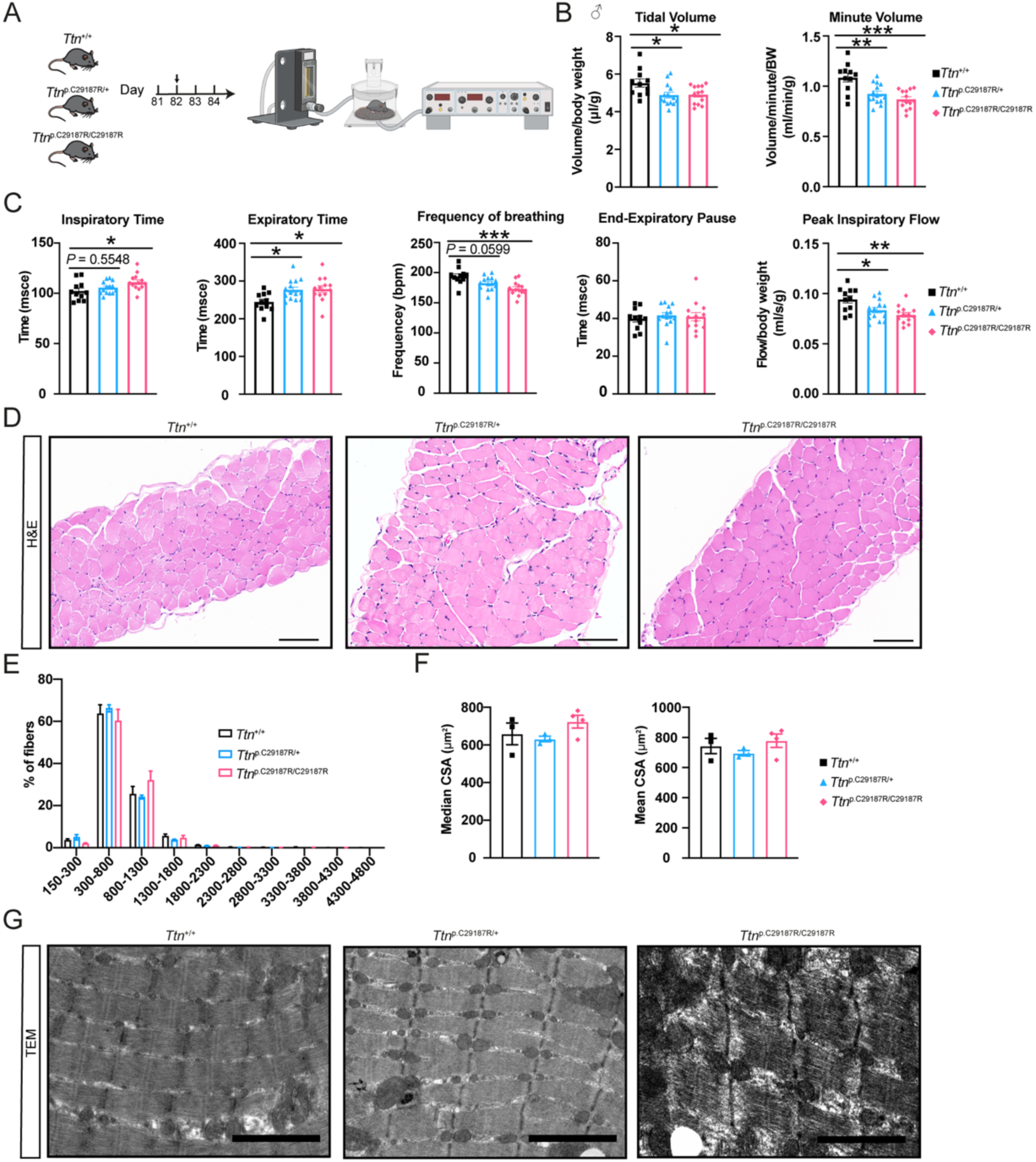
The T*t*n p.C29187R mutation causes respiratory dysfunction with focal diaphragm ultrastructural abnormalities in male mice. **(A)** Schematic of the whole-body plethysmography (WBP) paradigm used to assess respiratory function in male mice of the indicated genotypes. **(B, C)** Quantification of respiratory parameters derived from the same whole-body plethysmography experiment and the same cohort of male mice of the indicated genotypes. (B) Body weight-normalised tidal volume (μL/g) and minute volume (mL/min/g). Tidal volume was converted from mL/g to μL/g by multiplying by 1,000. **(C)** Inspiratory time, expiratory time, end-expiratory pause, breathing frequency and body weight-normalised peak inspiratory flow (mL/s/g). *n* =11, 14 and 13 mice for *Ttn*^+/+^, *Ttn*^p.C29187R/+^ and *Ttn*^p.C29187R/C29187R^ mice, respectively. **(D)** Representative H&E-stained diaphragm sections from male mice of the indicated genotypes. *n* = 3-4 per genotype. Scale bars, 80 μm. **(E)** Distribution of diaphragm myofibre cross-sectional area (CSA) in male mice of the indicated genotypes. **(F)** Quantification of median and mean diaphragm myofibre cross-sectional area in male mice of the indicated genotypes. **(G)** Representative TEM images of diaphragm muscle from male mice of the indicated genotypes. Mutant diaphragm muscle showed mild and focal ultrastructural irregularities, including subtle sarcomere disorganisation and altered myofibrillar alignment. These changes were less prominent than those observed in TA muscle. *n* = 3 mice per genotype. Scale bars equal to 2 μm. Data are shown as mean ± SEM (B, C, E, F). ∗*P* < 0.05; ∗∗*P* < 0.01; ∗∗∗*P* < 0.001. Differences were analysed by one-way ANOVA, followed by Tukey’s multiple-comparisons test

We next examined whether the respiratory phenotype was associated with abnormalities in the lung or diaphragm, the principal respiratory muscle. H&E and Masson staining of lung sections from male mice did not reveal overt structural abnormalities or obvious fibrosis across genotypes (Supplementary Fig. 4B), arguing against overt pulmonary pathology as the primary explanation for the respiratory phenotype. Routine H&E staining of the diaphragm did not reveal overt degenerative pathology, fibre disorganisation or cytoplasmic body-like inclusions in mutant diaphragm muscle (Fig. 3D). Consistently, quantitative CSA analysis showed no robust genotype-dependent shift in myofibre size distribution, median CSA or mean CSA at this stage (Fig. 3E, F). Representative TEM images showed mild and focal disorganisation and altered myofibrillar alignment, although these changes were less prominent than those observed in TA muscle (Fig. 3G). Together with the plethysmography data, these findings suggest that respiratory dysfunction is present despite the absence of overt diaphragm pathology by routine histological assessment, with subtle focal ultrastructural abnormalities detectable in mutant diaphragm muscle.

### Young adult *Ttn* p.C29187R mice do not exhibit overt cardiac abnormalities

Having established that *Ttn* p.C29187R mice develop skeletal muscle weakness and respiratory dysfunction, we next examined whether the mutation also causes cardiac abnormalities, as cardiac involvement is not a consistent defining feature of HMERF but has been reported in a subset of patients(*17, 21*). Echocardiography showed no significant differences in ejection fraction (EF) or left ventricular internal diameter at systole (LVIDs) among the genotypes (Fig. 4A). Consistent with this, gross inspection together with heart weight-to-body weight ratio likewise did not indicate obvious cardiac enlargement (Fig. 4B). Histological assessment likewise did not reveal overt abnormalities: H&E staining of whole-heart sections and WGA staining of myocardial sections appeared comparable across genotypes, and cardiomyocyte cross-sectional area was unchanged in mutant hearts at this stage (Fig. 4C, D). Similar findings were also observed in female mice, in which cardiac function, gross morphology and myocardial histology were likewise largely preserved (Supplementary Fig. 5A-D). Together, these findings indicate that the *Ttn* p.C29187R mutation is not associated with overt functional or structural cardiac abnormalities at the ages examined, consistent with the limited cardiac involvement typically described in HMERF.

**Fig. 4:**
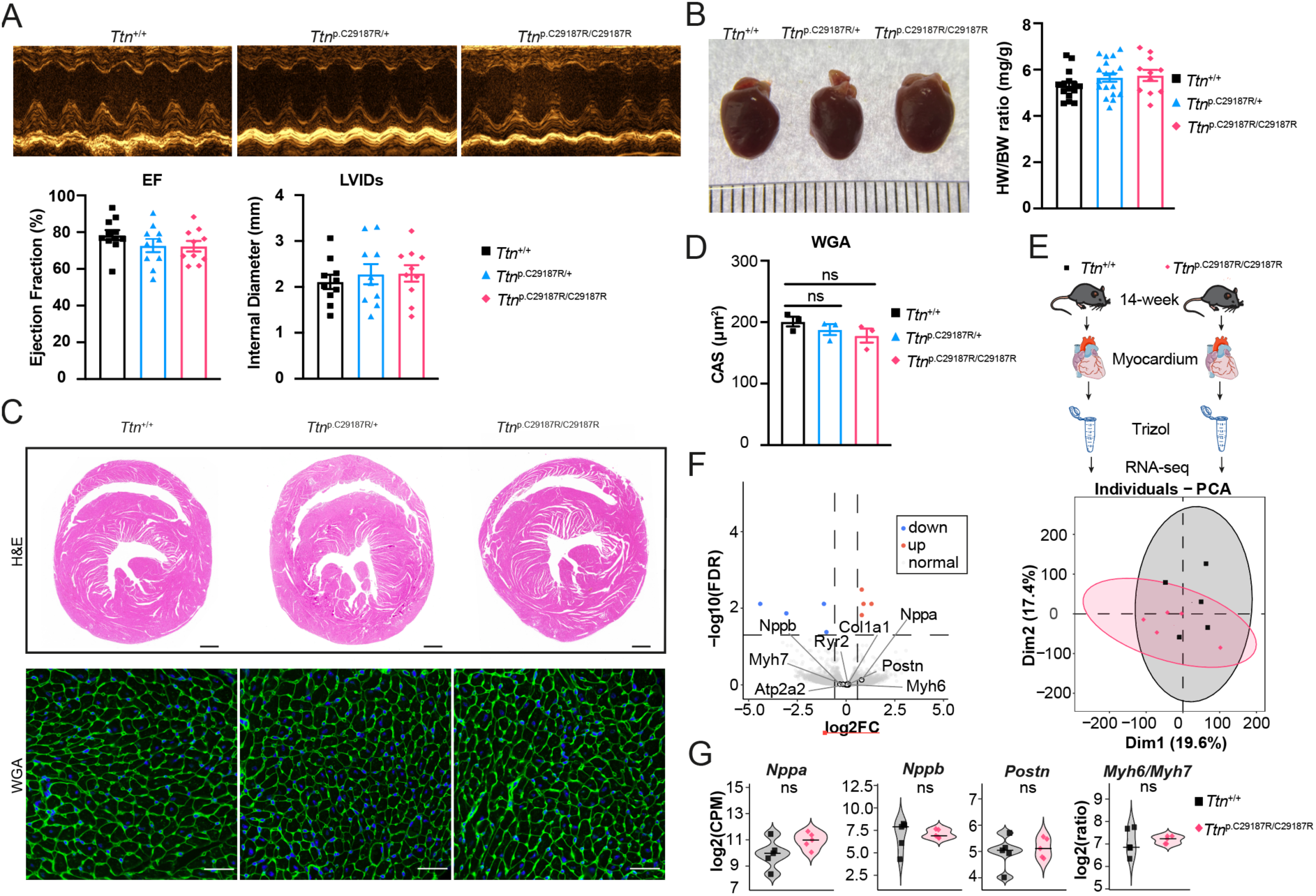
Cardiac phenotyping and myocardial transcriptomic profiling of *Ttn* p.C29187R mutant male mice. (**A**) Representative M-mode echocardiograms of male *Ttn*^+/+^, *Ttn*^p.C29187R/+^, *Ttn*^p.C29187R/C29187R^ mice at 14 weeks of age, with quantification of ejection fraction (EF) and left ventricular internal diameter at systole (LVIDs). *n* = 11, 10 and 10 mice for *Ttn*^+/+^, *Ttn*^p.C29187R/+^ and *Ttn*^p.C29187R/C29187R^ mice, respectively. Genotype symbols are as defined in Fig. 1. (**B**) Representative gross images of isolated hearts and quantification of heart weight/body weight ratio (HW/BW) in male mice of the indicated genotypes. *n* = 15, 18 and 11 mice for Ttn^+/+^, T*tn*^p.C29187R/+^ and T*tn*^p.C29187R/C29187R^ mice, respectively. **(C)** Representative H&E-stained transverse heart sections and WGA-stained myocardial sections from 15-week-old male mice of the indicated genotypes. *n* = 3 mice per genotype. Scale bars, 500 μm for H&E and 40 μm for WGA. **(D)** Quantification of cardiomyocyte cross-sectional area (CSA) based on WGA staining. *n* = 3 mice per genotype. **(E)** Schematic of the experimental design for myocardial RNA-seq. Myocardial tissue was collected from 14-week-old *Ttn*^+/+^ and *Ttn*^p.C29187R/C29187R^ male mice for transcriptomic analysis, followed by principal component analysis (PCA). *n* = 5 per genotype. (**F**) Volcano plot showing differentially expressed genes in myocardial RNA-seq from *Ttn*^+/+^ versus *Ttn*^p.C29187R/C29187R^ male mice. Significantly upregulated and downregulated genes are highlighted in red and blue, respectively, while non-significant genes are shown in grey. Dashed lines indicate the differential-expression thresholds of |log2FC| > log2(1.5) and FDR < 0.05. Representative genes related to cardiac stress, structural remodelling, contractile function and calcium handling are labelled. (**G**) Violin plots showing myocardial expression of representative cardiac stress/remodelling markers, including *Nppa*, *Nppb* and *Postn*, together with the *Myh6/Myh7* ratio in male *Ttn*^+/+^ and *Ttn*^p.C29187R/C29187R^ mice. Comparisons between two groups in RNA-seq expression plots were analysed by unpaired two-tailed Student’s t-test. Data are shown as mean ± SEM (A, B, D). ns, not significant; differences among three genotypes were analysed by one-way ANOVA followed by Tukey’s multiple-comparisons test.

To determine whether molecular changes might nevertheless be present in the absence of an overt cardiac phenotype, we performed RNA-seq on myocardial tissue from 14-week-old *Ttn*^+/+^ and *Ttn*^p.C29187R/C29187R^ male mice (Fig. 4E). Principal component analysis (PCA) showed only limited separation between the two genotypes, and differential expression analysis only identified 8 dysregulated genes (Fig. 4E, F). Examination of selected transcripts associated with cardiac stress and remodelling showed no robust genotype-dependent alterations in mutant myocardium. Although *Nppa* showed a modest upward trend, this change did not remain significant after FDR correction, and *Nppb*, *Postn* and the *Myh6/Myh7* ratio were likewise not significantly altered (Fig. 4G). Additional genes related to extracellular matrix remodelling, fibrosis and ion handling, including *Col1a1*, *Tgfb1*, *Atp2a2* and *Slc8a1*, were also not significantly changed (Supplementary Fig. 5E). Together with the preserved cardiac function, heart morphology and cardiomyocyte size, these data suggest that *Ttn* p.C29187R mutant hearts do not exhibit a clear molecular signature of overt cardiac remodelling at this stage.

Collectively, these findings show that male *Ttn*^p.C29187R/C29187R^ mice reproduce several clinically relevant skeletal-muscle and respiratory features of HMERF while lacking overt cardiac abnormalities at the stage examined.

### Skeletal muscle RNA-seq reveals sarcomere remodelling, stress response and metabolic adaptation in mutant TA muscle

To determine whether the structural and functional abnormalities observed in mutant skeletal muscle were accompanied by transcriptional remodelling, we performed RNA-seq analysis on TA muscles from 14-week-old *Ttn*^+/+^ and *Ttn*^p.C29187R/C29187R^ mice. Principal component analysis (PCA) showed genotype-associated separation between wild-type and mutant samples (Fig. 5A). Differential expression analysis further identified genotype-associated transcriptional changes in mutant TA muscle (Fig. 5B).

**Figure 5.**
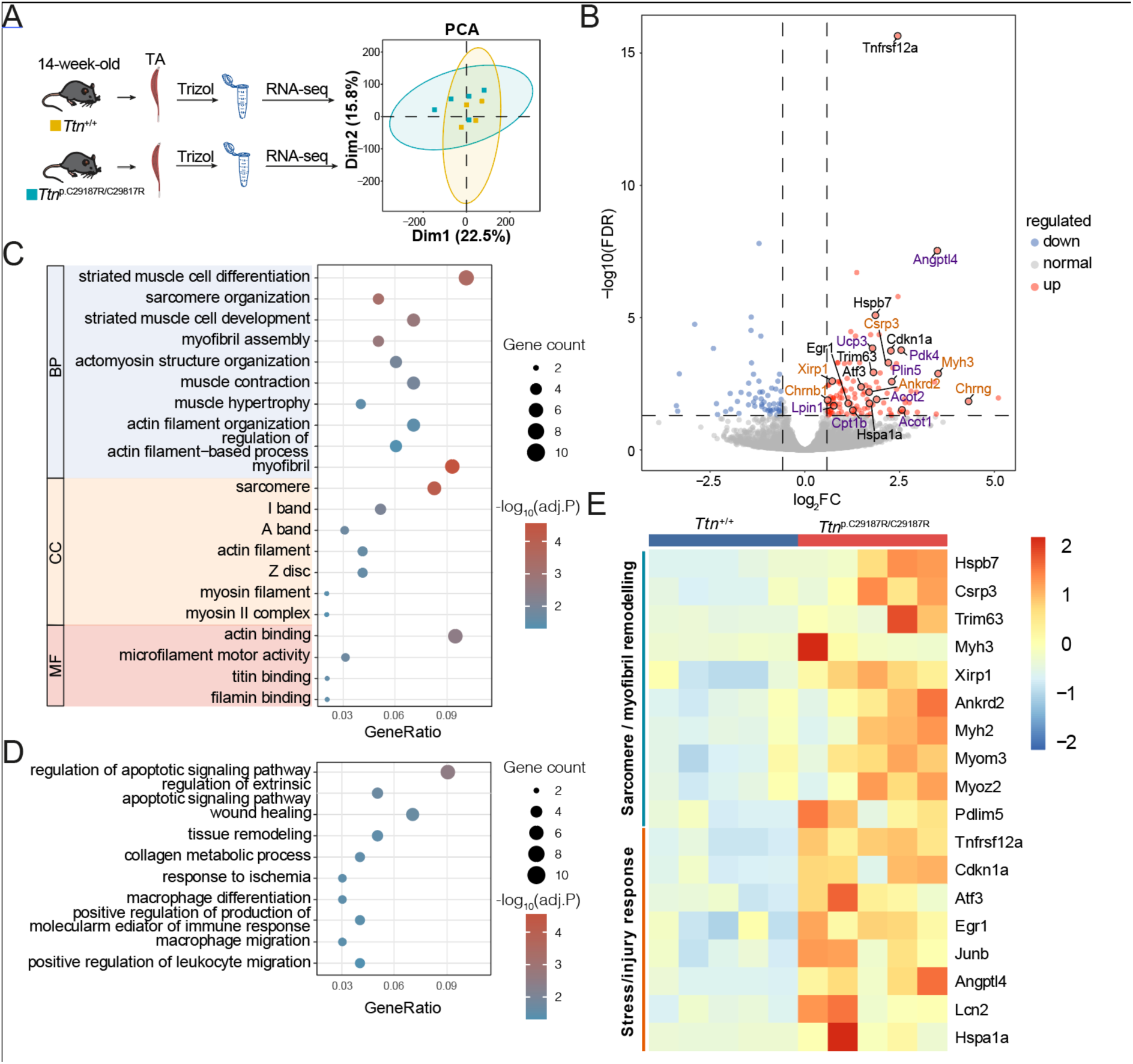
TA muscle RNA-seq reveals sarcomere-remodelling and stress-related transcriptional programme in *Ttn* p.C29187R mice. **(A)** Schematic of the RNA-seq workflow. TA muscles were collected from 14-week-old male *Ttn*^+/+^ and *Ttn*^p.C29187R/C29187R^ mice for RNA extraction and bulk RNA-seq analysis. Principal component analysis (PCA) of RNA-seq samples is shown on the right, with each point representing one biological sample, *n* = 5 mice per genotype. Ellipses indicate sample distribution for each genotype. **(B)** Volcano plot showing differentially expressed genes in TA muscle from *Ttn*^p.C29187R/C29187R^ mice compared with *Ttn*^+/+^ controls. Upregulated and downregulated genes are shown in red and blue, respectively, while non-significant genes are shown in grey. Dashed lines indicate the differential-expression thresholds of |log_2_FC| > log_2_(1.5) and FDR < 0.05. Representative genes associated with sarcomere remodelling, fibre injury/stress response and muscle regeneration are labelled. **(C)** GO enrichment analysis of sarcomere- and myofibril-associated terms among upregulated genes. Enriched biological process (BP), cellular component (CC) and molecular function (MF) terms are shown. Dot size represents the number of genes assigned to each term, and dot colour indicates -log_10_(adjusted *P* value). GeneRatio represents the proportion of genes enriched in each GO term. **(D)** GO enrichment analysis of fibre injury-, stress- and immune-response-related biological process terms among upregulated genes. Dot size represents gene count, and dot colour indicates -log_10_(adjusted *P* value). (E) Heatmap showing the expression patterns of selected differentially expressed genes associated with sarcomere/myofibril remodelling and fibre injury response in TA muscle. Expression values are shown as row-scaled z-scores calculated from log_2_(CPM + 1) values. Each column represents one biological sample.

Gene Ontology (GO) enrichment analysis of upregulated genes in mutant TA muscle revealed a transcriptional programme consistent with skeletal-muscle remodelling rather than a single isolated pathway change. The most prominent module was centred on the contractile apparatus, with enrichment of biological processes (BP) related to sarcomere organisation, myofibril assembly and actin–myosin filament organisation (Fig. 5C). Consistently, enriched cellular-component and molecular-function terms mapped predominantly to sarcomeric compartments and cytoskeletal binding functions, further supporting transcriptional remodelling of the contractile apparatus (Fig. 5C). Together, these data indicate that *Ttn* p.C29187R mutant muscle activates a coordinated transcriptional response affecting the structural and regulatory components of the myofibrillar system.

Alongside this contractile-remodelling signature, upregulated genes were also enriched for biological processes associated with tissue injury, cellular stress and inflammatory repair responses (Fig. 5D). Heatmap analysis of representative genes further supported the GO-based module structure. Genes associated with sarcomere and myofibrillar remodelling, including mechanosensitive and stress-responsive myofibrillar components such as *Ankrd2*, *Csrp3* and *Xirp1*, were increased in mutant TA muscle (Fig. 5E). In parallel, genes associated with cellular stress, injury and inflammatory-response pathways, represented by *Cdkn1a*, *Atf3*, *Junb*, *Lcn2* and *Hspa1a*, showed a similar upward trend in mutant samples (Fig. 5E). These data support a coordinated transcriptional response involving contractile-apparatus remodelling and stress-related transcriptional changes in *Ttn* p.C29187R mutant skeletal muscle. A related metabolic-stress signature was also detected among upregulated genes, with enrichment of pathways linked to nutrient and oxygen stress, lipid metabolism and oxidative-stress regulation (Supplementary Fig. 6A). Representative genes from this module were increased in mutant samples (Supplementary Fig. 6B), suggesting that the structural and stress-related responses are accompanied by altered metabolic-state regulation. In addition to these transcriptional responses, GO analysis also revealed significant enrichment of biological processes related to calcium ion transport, calcium sequestration and release of sequestered calcium into the cytosol (Supplementary Fig. 6C).

Together, these findings indicate that the *Ttn* p.C29187R mutation is associated with a broad skeletal-muscle transcriptional response characterised by sarcomere/myofibril remodelling, stress-related transcriptional changes, altered metabolic-state regulation and calcium-handling-related processes.

### Exploratory titin proximity proteomics identifies candidates associated with protein homeostasis

Having established that the *Ttn* p.C29187R mutation is associated with muscle dysfunction, sarcomere ultrastructural abnormalities and broad transcriptional remodelling, we next asked whether the mutation alters the local protein environment surrounding titin in vivo. Because titin is a giant sarcomeric scaffold whose full-length biochemical interrogation remains technically challenging, proximity labelling provides a strategy to capture mutation-associated changes in the native titin-proximal proteome. To address this, we generated TurboID-tagged knock-in mice by CRISPR-Cas9-mediated genome editing, placing TurboID at the endogenous titin C-terminus in both wild-type and *Ttn* p.C29187R mutant backgrounds (Fig. 6A). For clarity, C57BL/6JGpt, *Ttn*^+/+^-TurboID, and *Ttn*^p.C29187R/C29187R^-TurboID mice are hereafter referred to as WT, WT-KI, and Mut-KI, respectively. 14-week-old WT, WT-KI and Mut-KI mice received daily intraperitoneal biotin injections for 7 days, after which TA muscles were collected for streptavidin enrichment and LC-MS/MS analysis (Fig. 6B). To capture titin-proximal proteins and associated sarcomeric complexes in vivo, we adapted a streptavidin-based pulldown workflow from a published protocol(*22*), in which biotinylated proteins and associated protein assemblies were enriched before enzymatic digestion, rather than digesting lysates before streptavidin capture. The enriched bead-bound material was subsequently digested with LysC and trypsin before LC-MS/MS analysis.

**Fig. 6:**
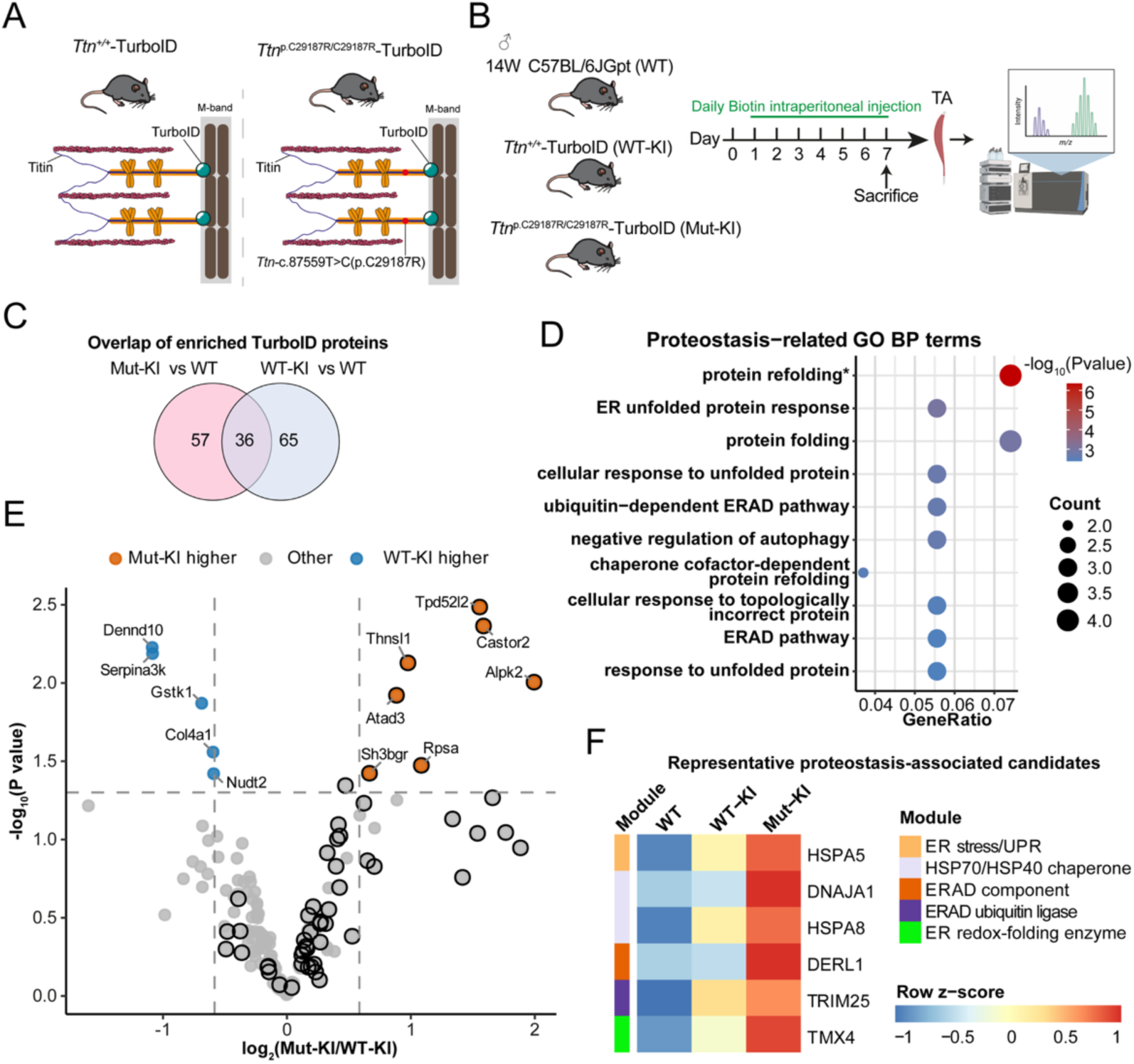
Exploratory titin proximity proteomics highlights protein-homeostasis-associated candidate proteins in *Ttn*p.C29187R mice. **(A)** Schematic of the *Ttn*^+/+^-TurboID and *Ttn*^p.C29187R/C29187R^-TurboID mouse models. TurboID was knocked into the C-terminal region of titin to label titin-proximal proteins in vivo. **(B)** Experimental design of titin proximity proteomics. Male 14-week-old C57BL/6JGpt, *Ttn*^+/+^-TurboID, and *Ttn*^p.C29187R/C29187R^-TurboID mice were treated with daily intraperitoneal biotin injections for 7 days, followed by harvesting of TA muscle for mass spectrometry analysis. WT, WT-KI, and Mut-KI denote C57BL/6JGpt, *Ttn*^+/+^-TurboID, and *Ttn*^p.C29187R/C29187R^-TurboID mice, respectively. n = 3 mice per group. **(C)** Venn diagram illustrating the overlap of proteins meeting the predefined enrichment criteria relative to non-TurboID WT control (fold change >1.5, *P* < 0.05) in Mut-KI and WT-KI TA muscle. Of the enriched proteins, 36 met the criteria in both comparisons, whereas 57 and 65 met the criteria only in the Mut-KI versus WT and WT-KI versus WT comparisons, respectively. **(D)** GO Biological Process enrichment analysis of 57 proteins meeting the background-enrichment criteria only in the Mut-KI versus WT comparison, highlighting selected proteostasis-related pathways, including protein refolding, ER stress, UPR, and protein folding. Dot size indicates gene count, and colour indicates −log10(*P* value). The asterisk indicates the term that remained significant after multiple-testing correction (adjusted *P* < 0.05). **(E)** Direct comparison of the titin-proximal proteome between Mut-KI and WT-KI samples. The x-axis shows log_2_(Mut-KI/WT-KI) and the y-axis shows −log_10_(*P* value). Proteins meeting both the fold-change threshold (>1.5-fold) and *P* < 0.05 are shown in orange for Mut-KI-higher proteins and blue for WT-KI-higher proteins; all other proteins are shown in grey. Black outlines denote the proteins that met the background-enrichment criteria only in the Mut-KI versus WT comparison. Dashed vertical and horizontal lines indicate the fold-change and *P*-value thresholds, respectively. No individual protein remained significant after Benjamini–Hochberg multiple-testing correction. **(F)** Heatmap showing representative proteostasis-related candidates selected from the Mut-KI background-enriched candidate set and grouped by functional annotation. Values represent group means of sample-level row z-scores across WT, WT-KI and Mut-KI samples.

PCA showed clear separation of the non-TurboID WT samples from the two TurboID knock-in groups, whereas WT-KI and Mut-KI samples showed substantial overlap, with some within-group variability in the Mut-KI group (Supplementary Fig. 7A). To minimise contributions from endogenous biotinylation, proteins were operationally defined as candidate titin-proximal proteins if they were enriched by >1.5-fold relative to WT with *P* < 0.05 (Supplementary Fig. 7B). Using these criteria, 93 proteins were enriched in Mut-KI mice, and 101 proteins were enriched in WT-KI mice relative to WT controls, with 36 proteins shared between the two enriched sets (Fig. 6C). GO analysis of the WT-KI enriched proteins showed predominant enrichment for sarcomeric and myofibrillar compartments, supporting the specificity of the endogenous titin proximity-labelling strategy (Supplementary Fig. 7C). Quantitative comparison of the 36 proteins meeting the enrichment criteria in both WT-KI and Mut-KI showed strongly correlated abundance profiles between the two groups (Supplementary Fig. 7D).

To directly assess genotype-associated differences within the titin-proximal proteome, we next compared Mut-KI and WT-KI samples directly (Fig. 6E). Several proteins met nominal fold change and *P* value thresholds, but no individual protein remained significant after Benjamini-Hochberg multiple-testing correction. Ranked pathway analysis of the quantifiable proximal proteome likewise did not identify GO Biological Process terms that remained significant after multiple-testing correction. These findings indicate that the direct genotype-associated differences were modest and heterogeneous at the present sample size.

We therefore treated the 57 proteins that met the predefined enrichment criteria in Mut-KI versus WT, but not in WT-KI versus WT, as a hypothesis-generating candidate set rather than as validated genotype-dependent differences. Unbiased GO Biological Process analysis of this candidate set identified several proteostasis-related terms among the top-ranked processes (Supplementary Fig. 7F). Focused visualisation of proteostasis-related GO terms further highlighted protein folding/refolding, ER stress, the unfolded protein response (UPR), ER-associated degradation (ERAD) and responses to aberrant protein conformations (Fig. 6D). Among these terms, protein refolding remained significant after multiple-testing correction.

Examination of the dual-comparison enrichment landscape further showed that several proteostasis-associated candidates, including DNAJA1, HSPA5/GRP78, DERL1, HSPA8, TRIM25 and TMX4, met the enrichment criteria only in the Mut-KI versus WT comparison, whereas HSPB7, BAG3 and UNC45B met the enrichment criteria in both background-relative comparisons (Fig. 6F; Supplementary Fig. 7E, G). Together, these data highlight proteostasis- and ER/SR-homeostasis-associated candidates from the background-relative comparisons, while direct comparison between WT-KI and Mut-KI did not identify statistically significant genotype-dependent protein changes after multiple-testing correction.

In sum, these findings establish male *Ttn*^p.C29187R/C29187R^ mice as a disease-relevant model of HMERF, recapitulating key disease-associated features including skeletal muscle weakness, respiratory dysfunction and the absence of overt cardiac abnormalities at the stage examined. At the transcriptomic level, mutant skeletal muscle exhibited a broad remodelling programme involving sarcomere/myofibril organisation, stress-related transcriptional changes, altered metabolic-state regulation and calcium/ion-handling-related processes. Titin proximity proteomics further identified exploratory candidates associated with proteostasis and ER/SR homeostasis. Together with the focal sarcomere and SR ultrastructural abnormalities, these findings provide a basis for further investigating the molecular mechanisms underlying skeletal muscle dysfunction in HMERF.

## Discussion

To date, peer-reviewed HMERF studies have largely been based on human genetic cohorts, clinical phenotyping, patient muscle pathology, and in vitro or structural analyses. Because HMERF is a rare disorder and access to well-characterised patient muscle samples is limited, the mechanistic investigation of disease initiation and progression has remained challenging.

Establishing an in vivo animal model that carries a patient-relevant titin mutation is therefore important for defining how HMERF-associated variants disrupt skeletal-muscle structure and function in their native sarcomere context.

In this study, we generated and characterised a patient-relevant *Ttn* p.C29187R knock-in mouse model corresponding to the most frequently reported human HMERF-associated variant, *TTN* NM_001267550.2: c.95134T>C (p.Cys31712Arg)(*10*). To our knowledge, this is the first study to systematically investigate the physiological, ultrastructural and molecular consequences of this specific substitution in the endogenous mouse *Ttn* context. Our findings showed that this single A-band titin variant is sufficient to induce a skeletal muscle phenotype characterised by reduced muscle performance, focal sarcomere abnormalities and respiratory involvement in young adult mice, without overt cardiac abnormalities at the stage examined. These features reproduce several clinically relevant aspects of human HMERF(*8, 23*). By integrating in vivo titin-proximity proteomics and skeletal-muscle transcriptomics, we further identified proteostasis- and ER/SR-homeostasis-associated candidate proteins and broader transcriptional remodelling in mutant skeletal muscle. Together, these findings provide a basis for investigating the relationship between sarcomere abnormalities, altered muscle homeostasis and skeletal muscle dysfunction in HMERF.

The clinical relevance of this model derives from both its genetic correspondence to the recurrent human *TTN* p.Cys31712Arg variant and its reproduction of selected skeletal-muscle and respiratory features of HMERF. The endogenous knock-in design enables the consequences of the disease-associated substitution to be examined within the native titin and sarcomeric context. Nevertheless, the model reproduces selected aspects rather than the full spectrum of human HMERF, as discussed below.

A key implication of our ultrastructural analysis is that functional impairment in *Ttn* p.C29187R mice is associated with focal abnormalities in sarcomere and SR organisation. These changes were heterogeneous rather than uniformly distributed, consistent with a spatially restricted subcellular phenotype rather than widespread degenerative pathology. The coexistence of sarcomeric disruption and SR swelling is notable given the central role of titin in sarcomere architecture and suggests that the consequences of the p.C29187R variant extend beyond the contractile apparatus to the intracellular membrane system. Compared with the more severe myofibrillar disruption and aggregate-rich pathology described in some human HMERF biopsies, the ultrastructural abnormalities in our young adult mouse model were relatively focal and limited in extent. Conversely, SR swelling was evident in mutant mouse muscle but has not been a prominent feature in most human HMERF biopsy descriptions, possibly reflecting differences in disease stage, sampled muscle, species context or the extent to which SR morphology has been systematically assessed. Together with the preservation of bulk skeletal-muscle mass, these findings suggest that the functional phenotype in this model is associated with myofibrillar instability and SR ultrastructural abnormalities rather than overt muscle wasting or widespread degenerative pathology.

The titin-proximity proteomics data provide a molecular entry point to understand how the *Ttn* p.C29187R mutation may influence the local sarcomeric environment. Notably, the 36 proteins enriched in both WT-KI and Mut-KI exhibited strongly correlated abundance profiles, consistent with the substantial overlap observed between the two TurboID groups. The direct Mut-KI versus WT-KI comparison identified several proteins meeting fold-change and *P* value thresholds; however, these changes were functionally heterogeneous, and neither individual proteins nor ranked GO Biological Process terms remained significant after multiple-testing correction. Against this background, functional analysis of the subset of proteins that met the predefined enrichment criteria relative to the non-TurboID WT background only in Mut-KI samples highlighted proteostasis-related processes, including protein folding/refolding, ER stress, the unfolded protein response and ER-associated degradation (ERAD). Although only the protein-refolding term remained significant after multiple-testing correction, the convergence of several related pathways and their contributing proteins highlights proteostasis- and ER/SR-homeostasis processes as potential areas for further investigation. Among the proteostasis-associated candidates, HSPA5/GRP78(*24, 25*) and DERL1(*26, 27*) are functionally linked to ER protein homeostasis and ER-associated degradation, whereas DNAJA1(*28, 29*) and HSPA8(*30, 31*) represent the cytosolic HSP70/HSP40 chaperone network, contributing to protein folding, degradation and broader stress-adaptive protein-quality-control processes(*28*). TMX4 and TRIM25 further point to redox/folding and ubiquitin-linked protein-quality-control processes(*32, 33*). Notably, DERL1 and DNAJA1 have also been implicated in skeletal-muscle stress and atrophic conditions, including cachexia(*34*), muscle injury(*35*) and exercise stress(*29*). These observations support the biological plausibility of a muscle stress/proteostasis response in the present model. Although these candidates were not statistically validated as genotype-dependent changes in the direct Mut-KI versus WT-KI comparison, previous evidence of chaperone relocalisation to titin-containing sarcomeric regions in hereditary myopathies(*36*) provides a rationale for further investigation.

Bulk RNA-seq further provided a broader tissue-level context for the exploratory findings from titin-proximity proteomics, revealing transcriptional programmes associated with skeletal muscle stress, injury and remodelling. Upregulation of *Hspb7*(*37*), *Csrp3*(*38*) and *Ankrd2*(*39*) was consistent with myofibrillar stress and sarcomere remodelling. In parallel, induction of *Atf3*, *Egr1*, *Junb* and *Cdkn1a* was consistent with cellular stress-response programmes(*40–43*). Increased *Angptl4*, *Pdk4* and *Ucp3* further suggested metabolic adaptation(*44–47*), while *Trim63*(*48*) and *Tnfrsf12a*(*49, 50*) indicated enhanced protein turnover and injury-associated remodelling. Together, these changes support a coordinated tissue-level response accompanying the structural and functional phenotype rather than implicating a single causal pathway.

In addition to these broader stress and remodelling programmes, RNA-seq also identified calcium-handling-related pathways, including calcium ion transport, calcium sequestration and release of sequestered calcium into the cytosol. ER/SR stress and Ca^2+^ homeostasis are closely interconnected, as disruption of ER/SR Ca^2+^ homeostasis can promote protein misfolding and ER stress, whereas ER-stress responses can alter the expression or function of Ca^2+^-handling machinery(*51*). Consistent with this relationship, ER/SR stress has been linked to impaired muscle homeostasis and weakness(*52, 53*). These findings were notable in light of the focal SR swelling observed by TEM and the proteostasis- and ER/SR-homeostasis-associated candidates highlighted by titin proximity proteomics. Whether these structural and molecular alterations are accompanied by functional changes in SR Ca²⁺ handling remains to be established.

Recent studies currently available as preprints have begun to establish in vivo models of HMERF. A medaka model carrying the orthologous p.Cys31712Arg substitution shows larval skeletal-muscle disorganisation, impaired locomotor behaviour and reduced mechanical performance, but does not show cytoplasmic bodies at the analysed stage(*14*). A separate mouse preprint models a different HMERF-associated variant, p.N31786K, and reports a more severe homozygous phenotype, including kyphosis, thoracic deformity, premature death and diaphragm cytoplasmic-body pathology(*15*). These studies suggest that HMERF phenotypes can vary substantially according to the specific variant, species, zygosity and disease stage examined. A humanised mouse line carrying the human *TTN* p.Cys31712Arg variant has also been deposited in the MMRRC repository (RRID:MMRRC_077425-JAX), although detailed phenotypic and molecular characterisation of this line has not yet been reported, to our knowledge. In this context, our *Ttn* p.C29187R knock-in model provides a complementary adult mammalian analysis of the most frequently reported human HMERF-associated variant, integrating skeletal-muscle performance, respiratory physiology, cardiac assessment and molecular profiling.

Previous structural and in vitro studies have suggested several non-mutually exclusive mechanisms by which HMERF-associated A-band titin variants may cause disease, including altered FN3-119 domain solubility(*54*), increased aggregation propensity(*55*) and disruption of myofibrillar protein homeostasis(*56, 57*). These mechanisms may represent different aspects of a broader disturbance in sarcomere homeostasis. In this context, the *Ttn* p.C29187R mouse model provides an in vivo framework for investigating the relationship between the molecular consequences of a recurrent HMERF-associated titin mutation and skeletal-muscle pathology. Rather than supporting a purely structural model of titin dysfunction, our findings suggest that the *Ttn* p.C29187R mutation is associated with sarcomere abnormalities and SR ultrastructural alterations, accompanied by transcriptional remodelling and exploratory proteomic findings related to proteostasis and ER/SR homeostasis in skeletal muscle.

Human HMERF is typically caused by heterozygous dominant *TTN* variants, with no consistent sex bias reported, whereas the clearest phenotypes in our model were observed in male homozygous *Ttn* p.C29187R mice. This discrepancy suggests that disease manifestation in mice may be influenced by allele dosage, sex-dependent modifiers, species-specific titin biology or differences in disease timescale. Moreover, classical human HMERF pathology often includes cytoplasmic bodies, rimmed vacuoles and aggregate-rich myofibrillar degeneration, whereas these features were not prominent in our young adult mice at the stage examined. Conversely, focal SR swelling was evident in the mouse model but has not been systematically established as a defining pathological feature of human HMERF muscle. Thus, this model reproduces selected skeletal-muscle and respiratory aspects of HMERF rather than the full pathological spectrum of the human disease. A side-by-side comparison of major human and mouse phenotypes is provided in Supplementary Table 2.

Several limitations should be considered. First, our analysis focused on young adult mice, and therefore cannot determine the temporal progression of the phenotype or whether overt aggregate pathology emerges with ageing. Second, although routine histology did not reveal obvious cytoplasmic body-like inclusions, specialised aggregate markers and myofibrillar pathology markers will be required to exclude subtle protein-aggregate pathology. Third, TurboID was inserted at the C-terminal M-band region of titin, whereas the HMERF-associated mutation is located in the A-band FN3-119 domain. Therefore, the identified proteins should not be interpreted as direct interactors of the mutated domain. Furthermore, the potential effects of TurboID tagging on titin expression, localisation and muscle function have not been independently evaluated, and proximity proteomics alone cannot distinguish changes in protein abundance from alterations in molecular proximity. Finally, the functional consequences of the observed SR ultrastructural abnormalities and calcium-handling-related transcriptional changes remain to be established. Direct assessments of SR Ca²⁺ handling, excitation–contraction coupling and diaphragm contractile function will be required to further elucidate the mechanisms underlying skeletal muscle weakness and respiratory dysfunction in this model.

The relatively mild phenotype and viability of *Ttn* p.C29187R mice at the ages examined may make this model suitable for longitudinal studies of HMERF progression. Future investigations could determine whether heterozygous mice develop more pronounced functional or pathological abnormalities with ageing and explore potential sex-related modifiers of disease manifestation. Non-invasive assessments, including whole-body plethysmography and exercise performance, may also provide functional outcome measures for evaluating therapeutic interventions, although their sensitivity to disease progression and treatment effects remains to be established.

In conclusion, we established and systematically characterised a *Ttn* p.C29187R knock-in mouse corresponding to the recurrent human HMERF-associated *TTN* p.Cys31712Arg variant. The integration of phenotypic, ultrastructural, transcriptomic and titin-proximity proteomic analyses reveals a skeletal muscle phenotype characterised by functional impairment, focal sarcomere and SR abnormalities, and associated molecular remodelling. These findings broaden the pathogenic framework of HMERF and identify proteostasis, ER/SR homeostasis and calcium handling as candidate pathways for future mechanistic and therapeutic investigation.

## Methods

### Experimental animals

#### Generation of *Ttn* C29187R knock-in mice

The C29187R missense mutation (TGT→CGT) in the murine *Ttn* gene was introduced on a C57BL/6JGpt genetic background using CRISPR/Cas9-mediated homologous recombination (generated by Gempharmatech Co., Ltd., China) (Fig. 1A). Two guide RNAs targeting the mutation site were designed and synthesised in vitro. The donor vector contained the C29187R mutation and an additional synonymous substitution (GGC→GGA) within the S1 target site to disrupt the protospacer adjacent motif (PAM) and prevent Cas9 re-cutting, thereby improving the specificity and efficiency of homology-directed repair (HDR). The donor sequence was flanked by ∼1 kb left and right homology arms and verified by Sanger sequencing before injection. Cas9 mRNA, gRNA, and the donor vector were co-injected into fertilised C57BL/6JGpt oocytes, which were subsequently transferred into the oviducts of pseudopregnant female mice. Genomic DNA was extracted from tail biopsies of 5-7-day-old pups. PCR amplification yielded 629 bp products for both wild-type and mutant alleles. Alleles were discriminated solely by Sanger sequencing (Fig. 1B). Heterozygous founders were bred with wild-type C57BL/6JGpt mice to obtain F1 offspring, which were genotyped in the same manner. Detailed sequences of the gRNAs and genotyping primers are provided in Supplementary Table 1.

#### Generation of *Ttn*-TurboID knock-in mice

To enable in vivo proximity labelling of titin-associated proteins, *Ttn*-TurboID knock-in mice were generated using CRISPR/Cas9-mediated homologous recombination (generated by Gempharmatech Co., Ltd., China). The TurboID coding sequence was inserted in-frame at the C-terminus of the endogenous *Ttn* locus using the same targeting strategy in two genetic backgrounds. The donor vector contained the TurboID coding sequence and linker sequence flanked by approximately 1.5-kb left and right homology arms targeting the C-terminal region of *Ttn*, allowing TurboID to be expressed as a C-terminal fusion protein with full-length titin under the control of the native *Ttn* regulatory elements. For *Ttn*-TurboID mice, the targeting strategy was applied in wild-type C57BL/6JGpt embryos. For *Ttn*^p.C29187R/C29187R^-TurboID mice, the same targeting strategy was applied independently in homozygous *Ttn*^p.C29187R/C29187R^ embryos, thereby enabling TurboID to be fused to mutant titin. Cas9 mRNA, gRNA and the donor vector were co-injected into fertilised oocytes, which were subsequently transferred into the oviducts of pseudopregnant female mice. Correctly targeted *Ttn*-TurboID knock-in founders were identified by 5′- and 3′-junction PCR and confirmed by Sanger sequencing. Knock-in zygosity was determined by combining junction PCR with detection of the corresponding wild-type allele. Primer sequences are provided in Supplementary Table 1. All mice used for proximity-labelling experiments were maintained on the C57BL/6JGpt background and analysed as age- and sex-matched cohorts unless otherwise stated.

#### Mice

C57BL/6JGpt female mice were purchased from Gempharmatech Co., Ltd. (China). All mice were housed in a pathogen-free facility and had free access to water and standard rodent chow under the following conditions: 21 °C ambient temperature, 50-60% humidity, 12 h dark/light cycle. Animals were euthanised by cervical dislocation, and ARRIVE guidelines were followed. All animal procedures were approved by the Animal Welfare & Ethics Committee of Peking Union Medical College Hospital, Chinese Academy of Medical Sciences (approval no. XHDW-2023-165).

## METHOD DETAILS

### Grip strength test

Grip strength was assessed using a grip strength apparatus (47200, Ugo Basile, Italy). Mice were allowed to grasp the grid with their limbs and were gently pulled backwards until they released the grip. Each trial consisted of five consecutive measurements, and the maximum force normalised to body weight was recorded. Mice were given a 5-minute rest between measurements, and three trials were performed on three consecutive days.

### Rotarod performance test

Motor coordination was evaluated using a rotarod apparatus (47850, Ugo Basile, Italy). Mice underwent a 3-day training protocol prior to testing. On day 1, the rotation speed accelerated from 4 to 20 rpm within the first 5 min and was maintained at 20 rpm for the following 5 min; on day 2, from 4 to 30 rpm within 5 min, followed by 30 rpm for 5 min; and on day 3, from 4 to 40 rpm within 5 min, followed by 40 rpm for 5 min. At the beginning of each trial, mice were placed on the rod at a constant speed of 4 rpm before the acceleration program was initiated. Mice that failed to adapt to the apparatus during the training session were excluded from further testing.

During the testing phase, each trial consisted of three consecutive measurements in the accelerating mode (4-40 rpm within 5 min, followed by 40 rpm for 5 min), with a maximum trial duration of 10 min. A 10-min rest period was allowed between measurements. The maximum latency to fall was recorded for each trial. Experiments were repeated twice on two non-consecutive days.

### Treadmill performance test

The test of endurance to exercise was performed on a treadmill (ZH-PT/5S, Zhenghua, China). A modified version of a previously described protocol was used(*58*), adjusting the speed according to the mice’s age. Mice underwent three training sessions before testing. In the first training session, mice ran on the treadmill for 10 min at a constant speed of 13 cm/s. A shock grid mounted at the end of the treadmill delivered a 0.1 mA current to provide motivation for exercise. After two days, mice underwent three additional 10-min training sessions at 20 cm/s, 25 cm/s and 30 cm/s, with a 10-min rest period between sessions. The current intensity was raised to 0.4 mA. Lastly, mice were trained after two days for 5 min at 25 cm/s on the day of the test and allowed to rest for 10 min before starting the experiment. Mice ran at 25 cm/s, and the speed was increased by 4 cm/s every 3 min until a maximum speed of 41 cm/s. If the mouse was still running at this stage, the grade was increased every 3 min by 5%. The test was stopped when the mouse rested on the shock grid at the back of the treadmill for 5 s, and the maximum time spent on the treadmill and total running distance were recorded.

### Whole-body plethysmography

Whole-body plethysmography was performed as previously described(*59*), with minor modifications. In brief, awake, unrestrained mice were placed in a whole-body plethysmography chamber equipped with a bias airflow controller (WBP-4MS, EMKA, France), which maintained a constant flow of room air through the chamber. Mice were allowed to acclimatise to the plethysmography chamber for 2 h before data acquisition. Respiratory signals were then monitored for 1.5-2 h. Periods during which mice were sleeping, ambulating, grooming, sniffing, or otherwise active were excluded from analysis. Ten-minute periods of quiet resting breathing were selected for plethysmography measurements. The analysed respiratory parameters included tidal volume, minute volume, inspiratory time, expiratory time, end-expiratory pause, breathing frequency, and peak inspiratory flow. Tidal volume, minute volume and peak inspiratory flow were normalised to body weight, whereas inspiratory time, expiratory time, end-expiratory pause and breathing frequency were analysed without body weight normalisation. Body weight-normalised tidal volume was converted from mL/g to μL/g by multiplying by 1,000. Per-mouse mean values from the selected quiet-breathing periods were used for statistical comparisons between genotypes.

### Echocardiography

Cardiac function was assessed via transthoracic echocardiography. Briefly, mice were anaesthetised with inhaled isoflurane after chest hair removal and positioned supine on a plate equipped with electrocardiogram (ECG) electrodes. The depth of anaesthesia was adjusted according to heart rate, and image acquisition was initiated once the heart rate was stabilised at approximately 450 beats per minute. Body temperature was maintained at 37 °C using a heating pad. Echocardiographic assessment was performed using an ultrasound system (VINNO 6 LAB, VINNO, China). Echocardiographic measurements were obtained in the parasternal long-axis view. The parameters reported in this study included left ventricular ejection fraction (EF) and left ventricular internal diameter at systole (LVIDs). Per-mouse values were used for statistical comparison between genotypes.

### Histoenzymatic analysis

#### NADH-TR

Oxidative enzyme activity in skeletal muscle fibres was assessed using nicotinamide adenine dinucleotide tetrazolium reductase (NADH-TR) histochemical staining on fresh frozen muscle cryosections. Cryosections of tibialis anterior (TA), soleus (SOL), and extensor digitorum longus (EDL) muscles were incubated in freshly prepared NBT-NADH staining solution for 25 min at 37 °C. The staining solution contained 1 mg/mL nitro blue tetrazolium (NBT; Sigma-Aldrich, N6876, USA) and 0.8 mg/mL reduced β-nicotinamide adenine dinucleotide (NADH; Sigma-Aldrich, N-8129, USA) in 0.2 M Tris-HCl buffer, pH 7.4, and was filtered before use. After incubation, sections were washed three times in deionised water, dehydrated through graded ethanol, and mounted with glycerol jelly mounting medium (Beyotime, C0187, China). Images were acquired under bright-field microscopy using an inverted microscope (IX71, Olympus, Japan).

#### Histological analysis H&E staining

Fresh muscles, hearts and lungs were fixed in 4% paraformaldehyde for 24-72 h, depending on tissue size. After fixation, tissues were trimmed and placed into embedding cassettes. Samples were dehydrated through a graded ethanol series (75%, 85%, 95%, 100% ×3), cleared in xylene (three changes, 30 min each), and infiltrated with paraffin wax at 65 °C (three changes, 1 h each). Paraffin blocks were prepared using a standard embedding station and cooled on a −20 °C cold plate before trimming. Sections of 3-4 µm thickness were cut with a rotary microtome, flattened on a 45-50 °C water bath, and mounted on glass slides. Slides were baked at 60 °C before staining.

For hematoxylin and eosin (H&E) staining, sections were deparaffinized in xylene (two changes, 20 min each), rehydrated through graded ethanol (100%, 100%, 75%), and rinsed in tap water. Slides were stained with hematoxylin for 3-5 min, differentiated in acid alcohol, and blued in Scott’s tap water substitute. After rinsing, sections were counterstained with eosin for 5 min, dehydrated in graded ethanol (85%, 95%, 100% ×3), cleared in xylene (two changes, 5 min each), and mounted with neutral resin. Images were acquired with an upright optical microscope (LV2000, Nikon, Japan).

#### Electron microscopy

For ultrastructural studies, freshly collected tibialis anterior and diaphragm were cut into 1 mm^3^ pieces and immediately fixed in 2.5% glutaraldehyde in 1× PBS for 1 h at room temperature. After washing with 0.1M PB (pH 7.4, three changes, 15 min each time), samples were post-fixed with 1% osmium tetroxide (OsO4) in 0.1 M PB (pH 7.4) for 2 h at room temperature, dehydrated through increasing concentrations of ethanol and embedded in Epon 812 epoxy resin (Structure Probe, CAS No.90529-77-4, USA). Longitudinal ultrathin sections (60-80 nm) were cut, stained with 2% uranyl acetate and lead citrate, and examined using a transmission electron microscope (HT7800, Hitachi, Japan).

#### WGA staining

Paraffin-embedded cardiac sections were deparaffinized in xylene and rehydrated through a graded ethanol series to distilled water. Heat-mediated antigen retrieval was performed in antigen retrieval buffer at 100 °C for 20 min, followed by natural cooling and washing in PBS. Sections were incubated with iF488-conjugated wheat germ agglutinin (WGA; Servicebio, G1730, China) diluted in PBS for 1 h at 37 °C in a humidified chamber. Nuclei were counterstained with DAPI for 10 min at room temperature in the dark. After washing in PBS, sections were mounted with antifade mounting medium and imaged using a fluorescence microscope (LV2000, Nikon, Japan).

#### Masson staining

Masson’s trichrome staining was performed using a commercial staining kit (Servicebio, G1006, China) according to the manufacturer’s protocol. Paraffin sections were deparaffinized, rehydrated, sequentially stained and differentiated using the kit solutions, dehydrated through ethanol and n-butanol, cleared in xylene, and mounted with neutral resin. Collagen fibres were stained blue, whereas muscle fibres and cytoplasm appeared red to purplish red. Images were acquired with an upright optical microscope (LV2000, Nikon, Japan).

#### Image analysis and quantification

Myofibre cross-sectional area (CSA) was quantified from H&E-stained whole transverse sections of tibialis anterior (TA), extensor digitorum longus (EDL), and diaphragm muscles. Whole transverse muscle sections were imported into QuPath software (version 0.7.0), an open-source platform for digital pathology image analysis(*60*). Myofibres were segmented using an open-source QuPath-based analysis workflow, with identical analysis parameters applied to all genotypes. Segmentation outputs were manually inspected, and automated detections were further filtered using pre-defined area- and shape-based quality-control criteria established by manual validation. Objects were retained for analysis only if they had an area between 150 and 6000 μm², solidity > 0.90, circularity > 0.65, and an aspect ratio < 2. Incorrectly segmented fibres, merged fibres, non-muscle regions, damaged regions, folded tissue areas, tissue edges, and obliquely sectioned fibres were excluded from the analysis. Individual myofibre CSA values were exported for downstream analysis. CSA distributions were generated from individual fibres, whereas per-mouse median and mean CSA values were calculated and used for statistical comparisons between genotypes.

For NADH-TR fibre-type quantification, all myofibres within the entire transverse muscle section of each mouse were manually classified as oxidative-like or glycolytic-like based on NADH-TR staining intensity by visual inspection. No automated intensity threshold was applied. The proportion of each fibre category was calculated for each mouse and used as the biological replicate for statistical analysis.

WGA-stained cardiac sections were imaged at the same anatomical level across samples and analysed using the Fiji distribution of ImageJ software (version 2.16.0/1.54p). For each animal, four myocardial regions were selected from four quadrants of the ventricular section, with at least one 20× field acquired per quadrant. Two sections separated by 100-200 μm were analysed per animal to improve sampling robustness. A minimum of 150 cardiomyocytes per animal was targeted for quantification. Regions corresponding to atrial tissue, valve-adjacent areas, papillary muscles, prominent trabeculae, perivascular thick-walled regions, folded or torn tissue, necrotic areas, and obviously obliquely sectioned myocardium were excluded from analysis. The green fluorescence channel corresponding to WGA staining was extracted after colour-channel splitting. Regions of interest were manually selected to exclude unsuitable areas, and non-selected regions were cleared before image processing. Images were background-subtracted using a rolling-ball radius of 50 pixels and denoised using a median filter with a radius of 2 pixels. WGA-positive membrane boundaries were segmented by automatic thresholding using the IsoData method, followed by binary conversion, dilation, closing, inversion, and hole filling to generate measurable cardiomyocyte profiles. The lower area cutoff was determined by manual validation of small detected objects, with objects below the validated single-cell detection range excluded. Aspect ratio was calculated as the fitted ellipse major axis divided by the minor axis, and objects with an aspect ratio >2 were excluded as likely obliquely sectioned, elongated, or merged profiles. Cardiomyocyte cross-sectional area values were exported for downstream analysis, and per-mouse mean values were used for statistical comparison between genotypes.

#### RNA sequencing

Total RNA was isolated from TA muscle and heart tissue of 14-week-old *Ttn*^+/+^ and *Ttn*^p.C29187R/C29187R^ male mice, using the TRIzol reagent (Invitrogen, 15596018, USA). Total RNA quality and concentration were assessed using a NanoDrop 2000 microspectrophotometer, and RNA integrity was evaluated using the LabChip GX Touch microfluidic capillary system. Quality-checked total RNA was used for poly(A)+ mRNA enrichment, fragmentation, cDNA synthesis, adaptor ligation and PCR amplification to generate RNA-seq libraries. Qualified libraries were pooled and sequenced on an Illumina platform to generate 150-bp paired-end reads. Raw reads were filtered to remove adaptor-containing, ambiguous and low-quality reads. Clean reads were aligned to the reference genome using HISAT2 v2.0.5, and gene-level count matrices were generated from the mapped reads for downstream differential expression analysis. Differential expression analysis was performed using edgeR. Lowly expressed genes were filtered before analysis, and library sizes were normalised using the trimmed mean of M-values method. Dispersion was estimated, and differential expression between genotypes was assessed using the negative binomial framework implemented in edgeR. P values were adjusted for multiple testing using the Benjamini-Hochberg method to control the false discovery rate (FDR). Genes with |log_2_ fold change| > log_2_(1.5) and FDR < 0.05 were considered differentially expressed. Gene Ontology enrichment analysis of differentially expressed genes was performed using clusterProfiler, and adjusted *P* values were used for enrichment ranking and visualisation.

#### LC-MS/MS-based proximity proteomics

For in vivo TurboID proximity labelling, mice received biotin (24 mg/kg body weight; 2.4 mg/mL, 10 μL/g) by intraperitoneal injection once daily for seven consecutive days, after which tissues were collected. Frozen tissue samples were lysed, mechanically homogenised and sonicated. Lysates were clarified by centrifugation, and protein concentrations were determined and normalised across samples. Aliquots of lysates were assessed by SDS-PAGE, Ponceau staining and anti-biotin immunoblotting for quality control. Biotinylated proteins and associated protein complexes were enriched at the protein level using streptavidin magnetic beads before enzymatic digestion. After extensive washing, bead-bound proteins were reduced, alkylated and digested on-bead with LysC and trypsin. Peptide-containing supernatants were collected, dried, desalted using C18 material and analysed by LC-MS/MS.

Peptides were reconstituted in 0.1% formic acid and analysed using a Vanquish Neo UHPLC system coupled to an Orbitrap Astral mass spectrometer (Thermo Fisher Scientific, USA). Peptides were separated on a reversed-phase analytical column using a low-pH acetonitrile gradient and acquired in positive ion mode using data-independent acquisition (DIA). Raw mass spectrometry data were processed using Spectronaut against the reviewed mouse UniProt database. Trypsin was specified as the digestion enzyme, with up to two missed cleavages allowed. Carbamidomethylation of cysteine was set as a fixed modification, and protein N-terminal acetylation and methionine oxidation were set as variable modifications. The false discovery rate was controlled at 1%. Label-free protein quantification values were exported from Spectronaut for downstream analysis.

#### Bioinformatic analysis and data visualisation

Downstream bioinformatic analyses and data visualisation were performed in R (version 4.4.1). For RNA-seq data, edgeR-derived differential expression results and TMM-normalised expression matrices were used for volcano plots, single-gene expression plots, heatmaps and Gene Ontology enrichment analyses. Single-gene expression values were shown as log₂-transformed normalised CPM values.

For proteomics data, protein-level abundance matrices exported from Spectronaut were used for differential enrichment analysis, overlap analysis, heatmap generation and functional enrichment analysis. Proteins enriched by >1.5-fold relative to the non-TurboID WT group with *P* < 0.05 were operationally defined as candidate titin-proximal proteins. Proteins meeting these criteria in both the WT-KI versus WT and Mut-KI versus WT comparisons were classified as shared background-enriched candidates, whereas proteins meeting the criteria in only one comparison were classified as WT-KI-only or Mut-KI-only background-enriched candidates, respectively. For the 36 shared enriched proteins, mean log₂ calibrated abundances in WT-KI and Mut-KI samples were compared using Pearson correlation. To directly assess genotype-associated differences within the experimentally defined titin-proximal proteome, proteins identified in the union of the WT-KI-only, Mut-KI-only and shared candidate sets were analysed by direct Mut-KI versus WT-KI comparison. Proteins quantified in at least two biological replicates per genotype were retained. Calibrated abundance values were log2-transformed, and differential abundance was assessed using the limma framework with empirical Bayes moderation. Log2 fold changes, *P* values and Benjamini–Hochberg-adjusted *P* values were calculated for each protein. Proteins with fold change >1.5 and *P* < 0.05 were highlighted for descriptive visualisation, whereas adjusted *P* values were used to assess significance after multiple-testing correction.

Gene Ontology enrichment analyses were performed using clusterProfiler, with the quantified protein set used as the background universe where applicable. For the Mut-KI-only background-enriched candidate set, GO terms were ranked and visualised using *P* values, while multiple-testing-adjusted *P* values were additionally reported. To evaluate pathway-level differences independently of single-protein thresholds, ranked enrichment analysis was also performed on the directly quantified Mut-KI versus WT-KI proximal-proteome dataset using the complete ranked protein list. Plots were generated using R packages including ggplot2, ggrepel, pheatmap, ComplexHeatmap and clusterProfiler.

## Statistical analysis

Statistical analyses were performed using GraphPad Prism software (version 9.4.1). Data are presented as mean ± SEM unless otherwise stated. Statistical tests used for each experiment are indicated in the corresponding figure legends. For comparisons between two groups, a two-tailed unpaired Student’s t-test was used when appropriate. For comparisons among multiple groups, ordinary one-way ANOVA, Brown-Forsythe and Welch ANOVA, or Kruskal-Wallis test was used according to data distribution and variance assumptions, followed by the indicated post hoc multiple-comparisons test. *P* values < 0.05 were considered statistically significant. Significance was denoted as follows: ns, not significant; \**P* < 0.05, \*\**P* < 0.01, \*\*\**P* < 0.001 and \*\*\*\**P* < 0.0001.

## Acknowledgments

This work was supported by National Infrastructures for Translational Medicine (Peking Union Medical College Hospital) through experimental equipment and research services. The authors specifically acknowledge the Biomedical Engineering Facility, the Center for Bioinformatics, and the Laboratory Animal Research Facility of National Infrastructures for Translational Medicine, Institute of Clinical Medicine, Peking Union Medical College Hospital, Chinese Academy of Medical Sciences and Peking Union Medical College, Beijing 100730, for technical, bioinformatics, and animal facility support. The authors also acknowledge the State Key Laboratory of Common Mechanism Research for Major Diseases for institutional and research support. The authors further thank the laboratory of Prof. Chengyu Jiang at Institute of Basic Medical Sciences & School of Basic Medicine, Chinese Academy of Medical Sciences & Peking Union Medical College, for providing access to the whole-body plethysmography system used for respiratory phenotyping.

## Author Contributions

J.D., J.Z., and X.H. contributed equally to this work. W.C., Y.Z., and J.S. conceived and designed the study. J.D., J.Z., X.H., H.L., and H.S. developed the methodology. J.D., J.Z., X.H., and H.L. performed the experiments. L.L. and J.L. provided imaging support. J.D., J.Z., X.H., H.C., and H.Z. performed the formal analysis. J.D., H.C., and X.H. prepared the visualisations. Y.H., Y.N., M.L., and J.G. contributed to data organisation and interpretation. Funding acquisition was done by W.C. W.C., Y.Z., and J.S. administered and supervised the project.

J.D. wrote the original draft. J.D., W.C., Y.Z., and J.S. reviewed and edited the manuscript. All authors read and approved the final manuscript.

## Data Availability

The RNA-seq and mass spectrometry proteomics datasets generated in this study will be deposited in appropriate public repositories prior to publication in a peer-reviewed journal. Data supporting the findings of this study are available from the corresponding authors upon reasonable request.

