## Supplementary Information for "A *Ttn* p.C29187R knock-in mouse model recapitulates skeletal muscle and respiratory features of Hereditary Myopathy with Early Respiratory Failure"


#### Supplementary Figures

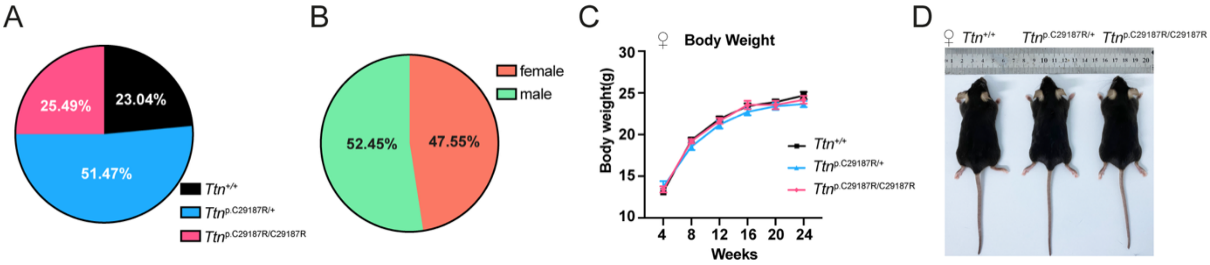



**Fig. S1: Mendelian inheritance, balanced sex distribution, and absence of overt growth abnormalities in female *Ttn* p.C29187R mice.**

**(A)** Genotype distribution of offspring obtained from heterozygous intercrosses. A total of 204 newborn mice from 16 independent litters were analysed, including 47 $Ttn^{+/+}$, 105 $Ttn^{p.C29187R/+}$, and 52 $Ttn^{p.C29187R/C29187R}$ mice, consistent with the expected Mendelian ratio of 1:2:1.

**(B)** Sex distribution of the same offspring cohort analysed in (A), showing 97 females and 107 males, consistent with the expected ratio of 1:1.

**(C)** Longitudinal body weight measurements of female mice of the indicated genotypes from 4 to 24 weeks of age. $n$ = 12-17 for each genotype. Data are shown as mean ± SEM. Statistical analysis was performed using a mixed-effects model (REML) with Geisser-Greenhouse correction, followed by Tukey’s multiple-comparisons test.

**(D)** Representative gross images of female mice of the indicated genotypes at 24 weeks of age.

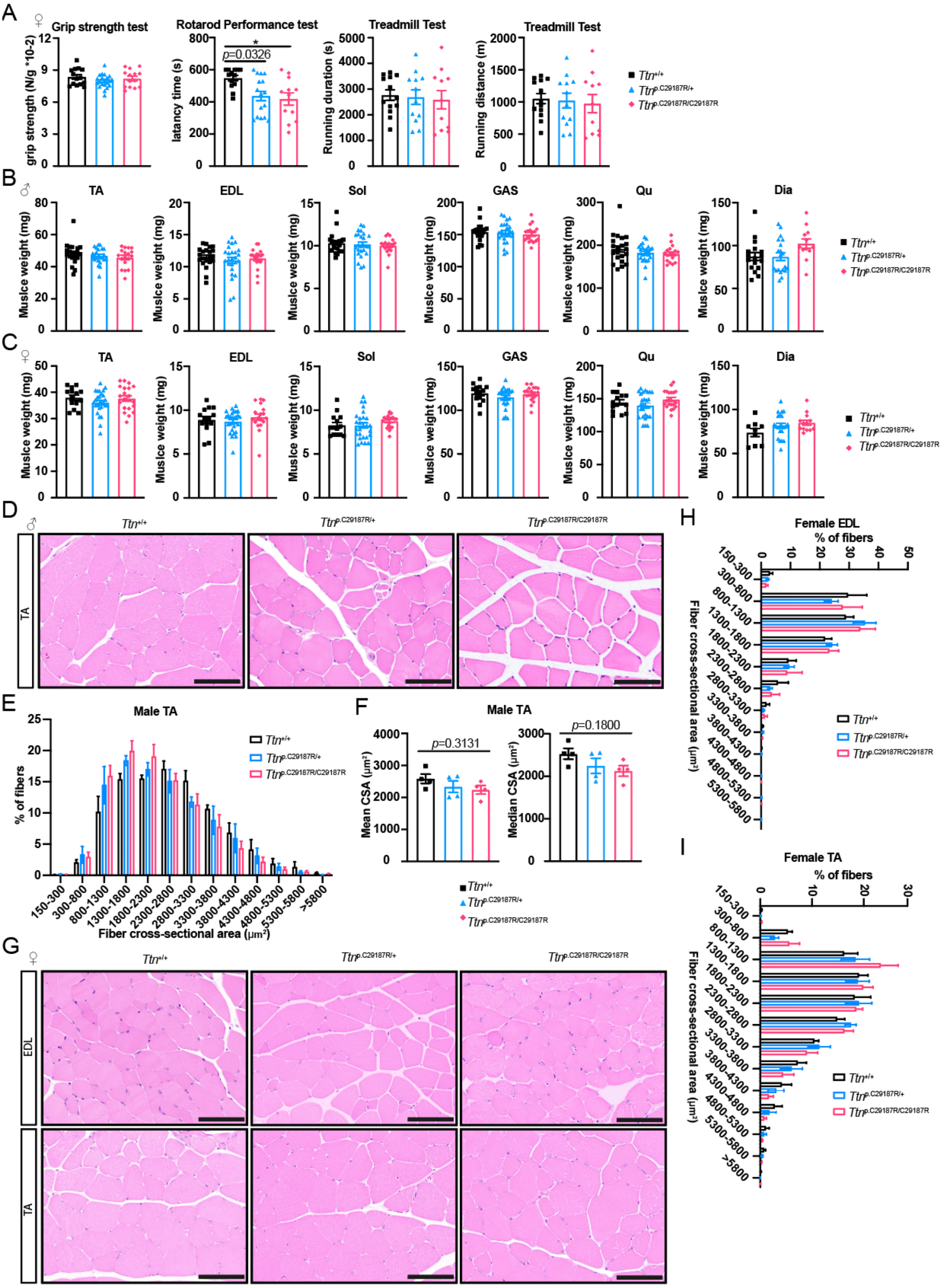


**Fig. S2: Limited skeletal muscle abnormalities in female *Ttn* p.C29187R mice and assessment of bulk muscle weight and TA histology.**

**(A)** Functional assessment of female mice of the indicated genotypes at 12 weeks of age, including grip strength, rotarod performance, treadmill running duration, and treadmill running distance. Female mutant mice showed only limited functional abnormalities, with a modest alteration detected in rotarod performance. For grip strength, $n$ = 14, 21 and 14 mice; for rotarod, $n$ = 11, 14 and 13 mice; and for treadmill tests, $n$ = 13, 12 and 11 mice for $Ttn^{+/+}$, $Ttn^{\mathrm{p.C29187R/+}}$ and $Ttn^{\mathrm{p.C29187R/C29187R}}$ mice, respectively. Genotype symbols are as defined in Fig. 1.

**(B, C)** Muscle weights of the indicated skeletal muscles in male **(B)** and female **(C)** mice. TA, tibialis anterior; EDL, extensor digitorum longus; SOL, soleus; GAS, gastrocnemius; QU, quadriceps; Dia, diaphragm. $n$ = 18-25 mice per genotype in (B) and $n$ = 14-27 mice per genotype in (C).

**(D)** Representative H&E staining of TA muscle sections from 15-week-old male mice of the indicated genotypes. $n$ = 4 mice per genotype. Scale bars, 80 μm.

**(E, F)** Frequency distribution of myofibre CSA and quantification of per-mouse median and mean CSA in TA muscles from 15-week-old male mice of the indicated genotypes. $n$ = 4 mice per genotype.

**(G)** Representative H&E staining of EDL and TA muscle sections from 15-week-old female mice of the indicated genotypes. $n$ = 3-4 mice per genotype. Scale bars, 80 μm.

**(H, I)** Myofibre cross-sectional area (CSA) distribution analysis of female EDL (H) and TA (I) muscles. Percentages were calculated for each mouse and are shown as the percentage of total fibres within each CSA bin.

Data are presented as mean ± SEM (A-C, E, F, H, I). ns, not significant; $*P < 0.05$. Differences among genotypes were analysed by one-way ANOVA followed by Tukey’s multiple-comparisons test.

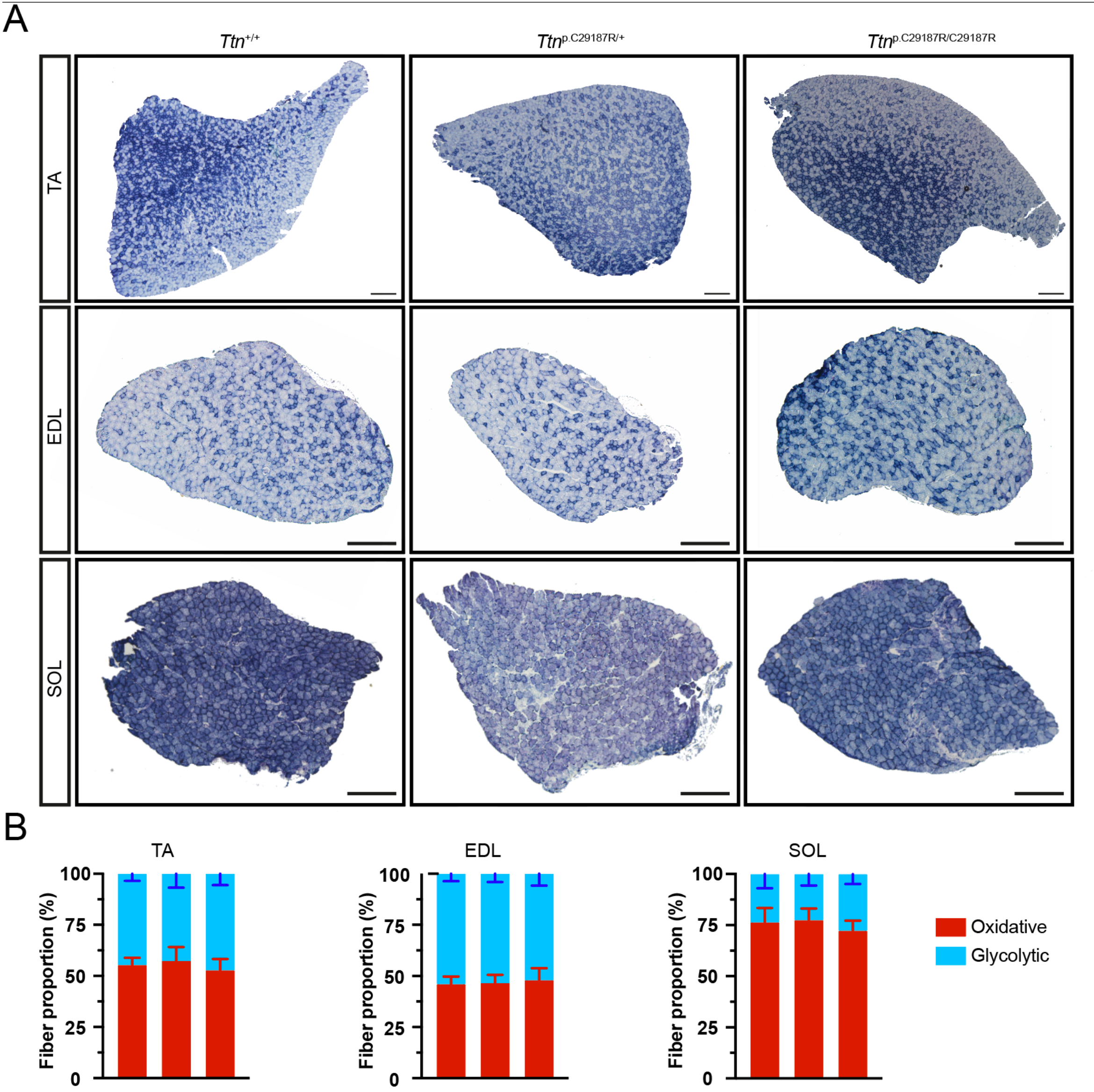


**Fig. S3: NADH-TR staining reveals no overt genotype-dependent alteration in skeletal muscle metabolic fibre profiles.**

**(A)** Representative NADH-TR-stained cross-sections of TA, EDL and SOL muscles from mice of the indicated genotypes. Darker fibres indicate higher oxidative enzyme activity, whereas lighter fibres indicate a more glycolytic metabolic profile. Images are displayed at different magnifications to accommodate differences in muscle cross-sectional size. $n$ = 3-6 mice per genotype. Scale bars, 200 μm.

**(B)** Quantification of the proportions of oxidative-like and glycolytic-like fibres in TA, EDL and SOL muscles from male $Ttn^{+/+}$, $Ttn^{p.C29187R/+}$ and $Ttn^{p.C29187R/C29187R}$ mice at approximately 14 weeks of age, based on NADH-TR staining. Data are presented as mean ± SEM. $n$ = 3-6 mice per genotype.

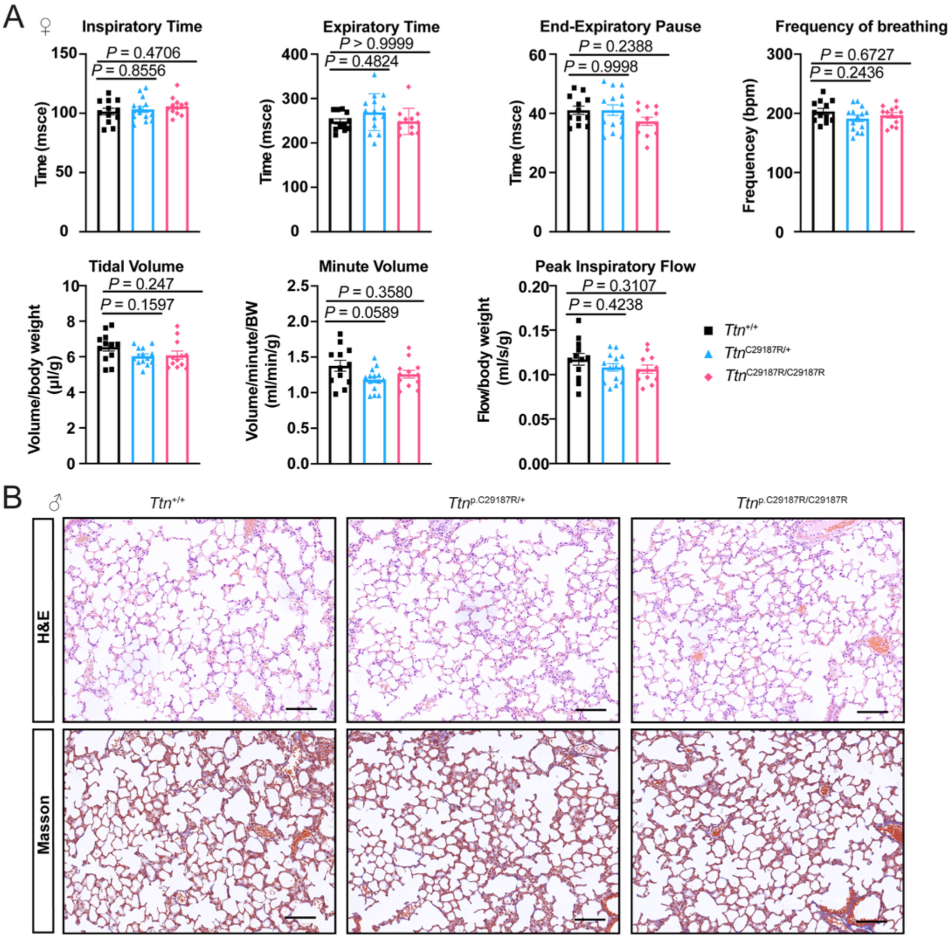


**Fig. S4: Additional respiratory assessment and lung histopathology in *Ttn* p.C29187R mice.**

**(A)** Quantification of respiratory parameters measured by whole-body plethysmography (WBP) in around 12-week-old female $Ttn^{+/+}$, $Ttn^{p.C29187R/+}$ and $Ttn^{p.C29187R/C29187R}$ mice, including inspiratory time, expiratory time, end-expiratory pause, breathing frequency, body weight-normalised tidal volume (μL/g), minute volume (mL/min/g) and peak inspiratory flow (mL/s/g). Tidal volume was converted from mL/g to μL/g by multiplying by 1,000. $n = 12$, 15 and 12 mice for $Ttn^{+/+}$, $Ttn^{p.C29187R/+}$ and $Ttn^{p.C29187R/C29187R}$ mice, respectively. Data are shown as mean ± SEM. ns, not significant; $P < 0.05$. Statistical significance was assessed using ordinary one-way ANOVA followed by Tukey’s multiple-comparisons test for normally distributed data, or the Kruskal–Wallis test followed by Dunn’s multiple-comparisons test for non-normally distributed data.

**(B)** Representative haematoxylin and eosin (H&E) and Masson’s trichrome staining of lung sections from 14-week-old male mice of the indicated genotypes. No overt structural abnormality or obvious fibrosis was observed across genotypes. $n = 3$ mice per genotype. Scale bars, 100 μm.

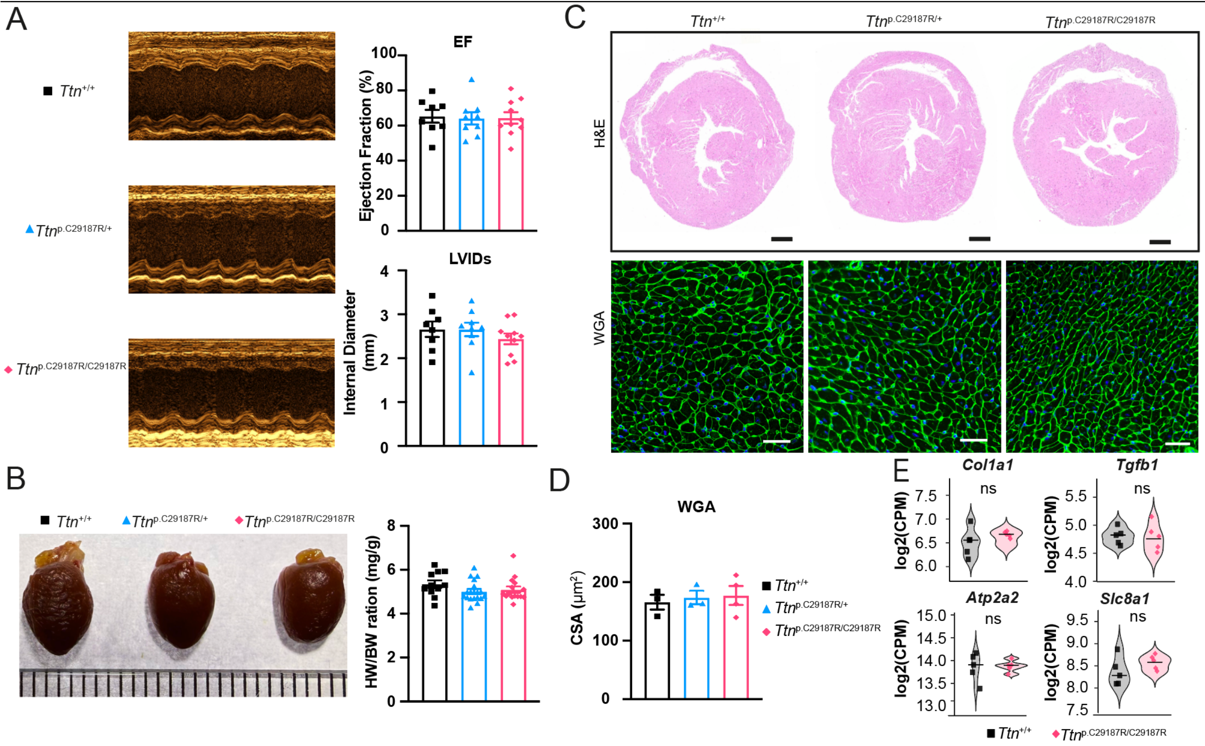



**Fig. S5: Additional cardiac phenotyping of female *Ttn* p.C29187R mice and myocardial gene expression analyses in male $Ttn^{p.C29187R/C29187R}$ mice.**

**(A)** Representative M-mode echocardiographic images and quantification of ejection fraction (EF) and left ventricular internal diameter at systole (LVIDs) in female $Ttn^{+/+}$, $Ttn^{p.C29187R/+}$ and $Ttn^{p.C29187R/C29187R}$ mice. $n$ = 8, 9 and 10 mice for $Ttn^{+/+}$, $Ttn^{p.C29187R/+}$ and $Ttn^{p.C29187R/C29187R}$, respectively.

**(B)** Representative gross morphology of isolated hearts and quantification of heart weight to body weight ratio (HW/BW) in female mice of the indicated genotypes. $n$ = 11, 18 and 15 mice for $Ttn^{+/+}$, $Ttn^{p.C29187R/+}$ and $Ttn^{p.C29187R/C29187R}$, respectively.

**(C)** Representative haematoxylin and eosin (H&E) staining of whole-heart cross-sections and wheat germ agglutinin (WGA) staining of myocardial sections from female mice of the indicated genotypes. $n$ = 3 mice per genotype. Scale bars, 500 μm (H&E) and 40 μm (WGA).

**(D)** Quantification of cardiomyocyte cross-sectional area (CSA) based on WGA staining in the same female mice shown in (C).

**(E)** Violin plots showing myocardial RNA-seq expression of *Col1a1*, *Tgfb1*, *Atp2a2*, and *Slc8a1* in male $Ttn^{+/+}$ and $Ttn^{p.C29187R/C29187R}$ mice, corresponding to the cardiac RNA-seq dataset shown in the main figure. Expression values are shown as $log_2CPM$. Differences between the two groups were analysed by unpaired two-tailed Student’s *t* test.

Bar-plot data in A, B and D are presented as mean ± SEM. ns, not significant; differences were analysed by one-way ANOVA, followed by Tukey’s multiple-comparisons test.

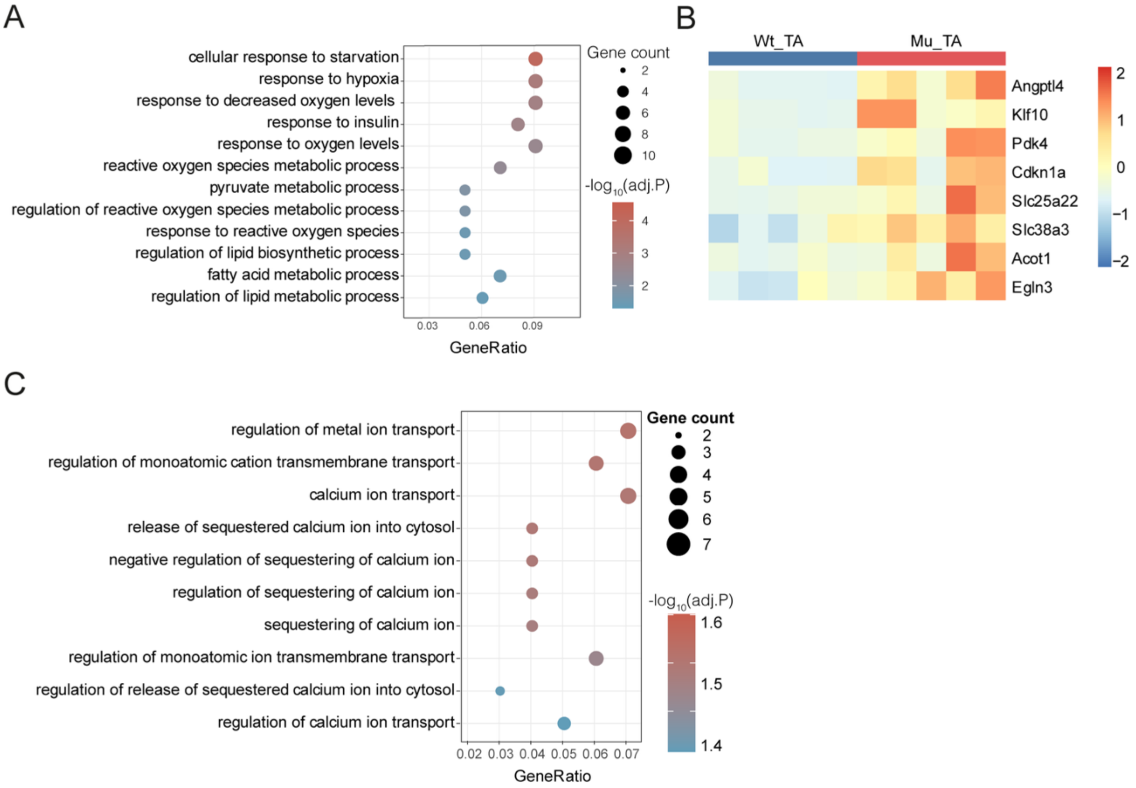



**Fig. S6. Metabolic, hypoxia- and calcium-handling-related transcriptional changes in TA muscle from $Ttn^{\text{p.C29187R/C29187R}}$ mice.**

**(A)** Selected GO Biological Process terms related to metabolic remodelling and hypoxia among upregulated genes in TA muscle RNA-seq data from $Ttn^{\text{p.C29187R/C29187R}}$ mice compared with $Ttn^{+/+}$ controls. Dot size represents gene count, and dot colour indicates $-\log_{10}$(adjusted *P* value). GeneRatio represents the proportion of input upregulated genes annotated to each GO term.

**(B)** Heatmap showing the expression patterns of selected upregulated genes associated with metabolic remodelling, hypoxia response and stress adaptation. Expression values are shown as row-scaled z-scores calculated from $\log_2(\text{CPM} + 1)$ values. Each column represents one biological sample.

**(C)** GO biological process enrichment analysis of calcium-handling-related terms from TA muscle RNA-seq data, related to Fig.5. Dot size represents the number of genes assigned to each term, and dot colour indicates $-\log_{10}$(adjusted *P* value). GeneRatio represents the proportion of genes enriched in each GO term.

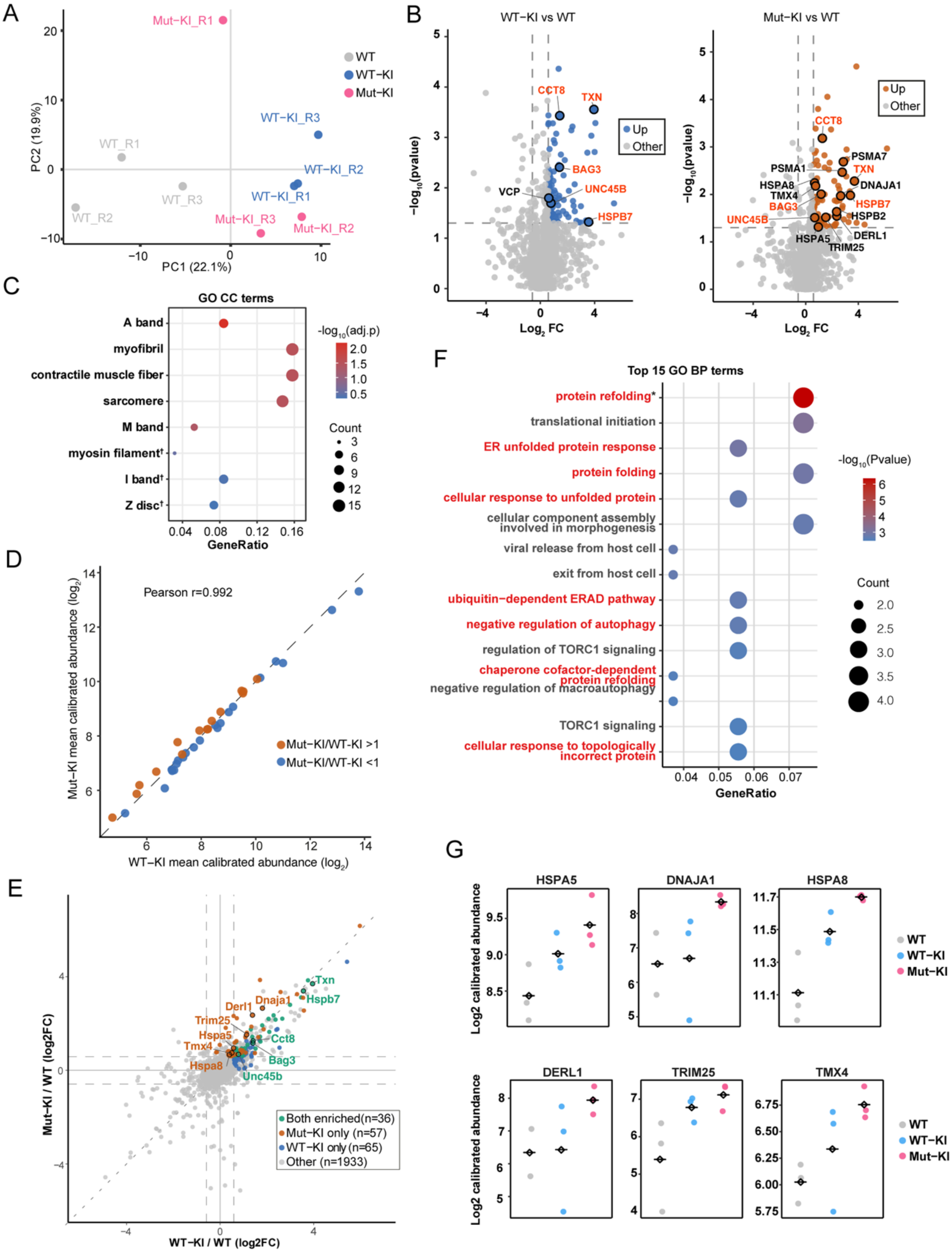


**Fig. S7: Validation and comparative analysis of the titin proximity proteome in TA muscle.**

**(A)** Principal component analysis (PCA) of the titin proximity proteome from WT, WT-KI, and Mut-KI TA muscle samples. WT, WT-KI, and Mut-KI denote C57BL/6JGpt, $Ttn^{+/+}$-

TurboID, and $Ttn^{\mathrm{p.C29187R/C29187R}}$ -TurboID mice, respectively. The same biological replicates as in Fig. 6 were analysed.

**(B)** Volcano plots of WT-KI vs WT and Mut-KI vs WT, showing proteins enriched relative to the non-TurboID WT background in the titin proximity proteome. Proteins meeting the enrichment criteria (fold change > 1.5, $P < 0.05$) are highlighted in blue in WT-KI vs WT and orange in Mut-KI vs WT, while all other detected proteins are shown in grey. Dashed lines indicate the fold-change and *P* value thresholds. Selected proteostasis-associated candidate proteins passing the enrichment criteria are marked with black circles and labelled. Among these labelled candidates, red gene labels indicate proteins that meet the enrichment criteria in both WT-KI vs WT and Mut-KI vs WT comparisons, whereas black labels indicate candidates meeting the criteria only in the corresponding comparison.

**(C)** GO Cellular Component enrichment analysis of proteins enriched in the WT-KI titin proximity proteome, showing sarcomere- and myofibril-associated terms. Dot size represents the number of proteins mapped to each GO term, and dot colour represents $-\log_{10}$(adjusted *P* value). Terms marked with a dagger passed the nominal *P*-value threshold but did not remain significant after multiple-testing correction (adjusted $P \geq 0.05$).

**(D)** Quantitative comparison of the 36 proteins meeting the enrichment criteria in both the WT-KI versus WT and Mut-KI versus WT comparisons. Mean $\log_2$-calibrated abundances in WT-KI and Mut-KI are plotted against each other, and the dashed line indicates equality ($y = x$). Proteins with a Mut-KI/WT-KI abundance ratio > 1 are shown in orange, whereas those with a ratio < 1 are shown in blue. Pearson’s correlation coefficient is indicated.

**(E)** Dual-comparison scatter plot showing enrichment patterns of titin-proximal proteins in Mut-KI TA and WT-KI TA relative to WT controls. Each dot represents one protein. Protein categories were defined using the same enrichment criteria as in (B). Green dots denote proteins meeting the criteria in both comparisons, orange dots denote proteins meeting the criteria only in Mut-KI, blue dots denote proteins meeting the criteria only in WT-KI, and grey dots denote other detected proteins. Dashed lines indicate the enrichment threshold at $\log_2 \mathrm{FC} = 0.585$.

**(F)** Top 15 GO Biological Process (GO BP) terms enriched among the 57 proteins meeting the background-enrichment criteria only in the Mut-KI versus WT comparison, ranked by *P* value. Dot size represents the number of proteins mapped to each GO term, and dot colour represents $-\log_{10}$(*P* value). The asterisk indicates the term that remained significant after multiple-testing correction (adjusted $P < 0.05$). The terms related to proteostasis, including protein folding/refolding, ER stress, the unfolded protein response (UPR), ER-associated degradation (ERAD), and responses to aberrant protein conformations, are highlighted in red.

**(G)** $Log_2$-calibrated abundances of representative proteostasis-associated candidates, including HSPA5, DNAJA1, HSPA8, DERL1, TRIM25 and TMX4, across WT, WT-KI and Mut-KI samples. Coloured circles represent individual biological replicates, and black open diamonds with horizontal bars indicate group means.

### Supplementary tables

**Supplementary Table 1. Sequences of gRNAs, PAMs, peptide linker and genotyping primers used for the generation and validation of *Ttn* p.C29187R and *Ttn*-TurboID knock-in mice.**

| Mouse model | Type | Name | Sequence |
| --- | --- | --- | --- |
| *Ttn* p.C29187R KI | gRNA | S1 | TCAGATTCTCCTGGCCCATG |
| | PAM | S1 PAM | TGG |
| | gRNA | S2 | TGACAGTGAGTTTTCCACAT |
| | PAM | S2 PAM | GGG |
| | genotyping primer | F1 | ACTGACAGTGAAGAACGCTAGTGGG |
| | genotyping primer | R1 | AATGATGTGCTCTTTGCCAGCC |
| *Ttn*-TurboID KI strategy | gRNA | S1 | CCTGGCCCTCTTACATAGAA |
| | PAM | S1 PAM | CGG |
| | gRNA | S2 | AATATCCGTTCTATGTAAGA |
| | PAM | S2 PAM | GGG |
| | Peptide Linker | Linker | GGGGS |
| | 5’ junction PCR genotyping primer | F1 | CGACGAAGGCAAAGTCCTAAC |
| | 5’ junction PCR genotyping primer | R1 | GGTCTCTCCTAACTGCTCGC |
| | 3’ junction PCR genotyping primer | F2 | ATCAGCCTCGACTGTGCCTTCTA |
| | 3’ junction PCR genotyping primer | R2 | AGCATCGAGTGTAAAGGGCC |
| | WT allele PCR primer | F1 | CGACGAAGGCAAAGTCCTAAC |
| | WT allele PCR primer | R2 | AGCATCGAGTGTAAAGGGCC |

**Note:** *Ttn*-TurboID and $Ttn^{\mathrm{p.C29187R/C29187R}}$-TurboID mice were generated using the same *Ttn*-TurboID targeting strategy. Nucleotide sequences are shown in the 5′ to 3′ direction. The peptide linker sequence is shown from N- to C-terminus. PAM, protospacer adjacent motif.

**Supplementary Table 2. Comparison of major features of human HMERF and the *Ttn* p.C29187R knock-in mouse model.**

| Feature | Human HMERF | Ttn $^{p.C29187R/+}$ | Ttn $^{p.C29187R/C29187R}$ | Concordance / interpretation |
| --- | --- | --- | --- | --- |
| **Inheritance** | Autosomal dominant; typically heterozygous | Heterozygous knock-in genotype | Homozygous knock-in genotype | Allele-dose/species difference |
| **Sex bias** | No established sex bias | Male-predominant, intermediate phenotype | Male-predominant phenotype | Mouse-specific male predominance |
| **Skeletal-muscle weakness** | Common and progressive | Mild/intermediate functional impairment | Clear reduction in muscle performance | Partially reproduced |
| **Respiratory involvement** | Common and may occur early | Intermediate respiratory changes | Clear respiratory dysfunction in males | Reproduced |
| **Cardiac involvement** | Uncommon / variable | No overt abnormality at 14 weeks | No overt abnormality at 14 weeks | Consistent at the stage examined. |
| **Cytoplasmic / necklace bodies** | Characteristic in established disease | Not detected by routine histology at the stage examined | Not detected by routine histology at the stage examined | Not reproduced at the stage examined |
| **Rimmed vacuoles** | Common in established disease | Not detected in examined sections | Not detected in examined sections | Not reproduced at the stage examined. |
| **Sarcomeric / myofibrillar abnormalities** | Characteristic myofibrillar / sarcomeric pathology | Focal abnormalities | Focal abnormalities | Partially reproduced |

**Note.** Human HMERF features are summarised from the clinical and pathological literature cited in the main manuscript. Mouse findings refer to the *Ttn* p.C29187R knock-in model at the ages and experimental stages examined in the present study. Concordance categories are descriptive and indicate the degree to which major human HMERF features were reproduced in the mouse model. Features not detected by the methods used in this study may still emerge with ageing or require more specialised pathological assessment. HMERF, hereditary myopathy with early respiratory failure.
